# A Chemogenetic Model of Oxidative Damage for Ocular Disease

**DOI:** 10.64898/2026.12.16.774624

**Authors:** Kanae E. Sasaki, Shuai Wang, Efrat Naaman, Adam Daniels, Maryna Ivanchenko, Apabrita Ayan Das, Thomas Michel, Constance L. Cepko

## Abstract

Oxidative damage occurs in several diseases that lead to loss of vision, including age-related macular degeneration (AMD). AMD leads to loss of high acuity and color vision and is one of the most frequent diseases affecting vision, particularly among older individuals. It lacks an effective treatment for the most prevalent form, the dry form, in part due to the lack of animal models. Multiple factors cause AMD, with oxidative damage considered one of the main drivers. We developed a chemogenetic oxidative stress model using transgenic mice with a Cre-inducible D-amino acid oxidase (DAAO). When animals expressing DAAO are fed substrate D-amino acids, the enzyme generates hydrogen peroxide in target tissues, causing oxidative stress. We targeted DAAO expression to the retinal pigment epithelial (RPE) cells, vascular endothelial cells, or rod photoreceptors. RPE-targeted oxidative stress caused vision loss, RPE degeneration, mitochondrial damage, epithelial-mesenchymal transition of RPE cells, and activation of the complement pathway. Oxidative stress in the RPE also caused degeneration of photoreceptors, while endothelial targeting had no observable impact. Targeting rods at low D-alanine concentrations led to RPE degeneration without rod loss, suggesting that the RPE is more vulnerable to oxidative stress than rods. An AAV that expresses NRF2, a transcription factor that induces genes that fight oxidative damage and represses those causing inflammation, showed that damage could be prevented. This model recapitulates aspects of dry AMD and enables mechanistic studies of cell type-specific vulnerability to oxidative stress and provides a model for the evaluation of therapeutics.

**Significance Statement:** Diseases that lead to loss of vision often include oxidative damage. AMD is one such disease and a leading cause of vision loss in older adults, robbing them of their quality of life. There is no effective treatment, partially due to lack of a good animal model. As oxidative damage is considered one of the causes of AMD, we developed an oxidative damage model based upon the expression of recombinant yeast enzyme, D-amino acid oxidase. This enzyme creates hydrogen peroxide and causes oxidative damage when an animal is fed its substrate, D-amino acids. The model phenocopies key features of AMD and enables mechanistic studies of cell type-specific vulnerability to oxidative stress and provides a model for the evaluation of therapeutics.

## Introduction

Multiple diseases lead to loss of vision, with an increase in prevalence as we age. One of the most frequent is age-related macular degeneration (AMD), the leading cause of vision loss in adults over 55 years of age (1-3). The disease primarily affects the central region of the eye, known as the macula, which is responsible for our high acuity, color, and daylight vision (4-5). Loss of high acuity vision significantly reduces the quality of life, as it severely limits daily activities, such as reading, driving, and face recognition (5). Late-stage AMD can be classified into two distinct forms: “wet” or neovascular AMD and “dry” AMD. Wet AMD is treatable with anti-VEGF injections, which reduce the growth and leakiness of invading blood vessels (6). However late-stage dry AMD, where there are patches of dead retinal pigment epithelial (RPE) cells, choriocapillaris, and photoreceptors, has limited treatment options (7-9).

Retinitis pigmentosa (RP) is another disease that leads to loss of vision (10-11). RP is typically caused by mutations in any one of a large number of genes, most of which are only expressed in rod photoreceptors, the cell type that enables vision in dim light (RetNet). After rods degenerate, oxidative damage, among other factors, appears to lead to degeneration of cone photoreceptors, which enable color and daylight vision, and RPE cells (12-13). Animal models that recapitulate RP are available (14), and have been used to determine that a reduction in oxidative damage slows vision loss (15-20). It is possible that similar treatments might be beneficial for AMD. However, the lack of good animal models has limited the exploration of such treatments. Modeling this disease is particularly challenging because no species other than humans are known to develop AMD. Even non-human primates, whose eyes most closely resemble those of humans, do not reliably develop the advanced forms of the disease (21). As a result, research into AMD disease etiology has mainly relied on human genetics, clinical trials, human samples, and animal models that phenocopy some aspects of this human disease.

While the underlying cause(s) of AMD are still being investigated, several lines of evidence suggest that oxidative damage plays a role in AMD etiology. First, increased oxidative damage, including age, cigarette smoking, obesity, and hypertension/cardiovascular disease, are risk factors for AMD (2-3, 22-25). Moreover, studies of donor eyes have revealed extensive molecular footprints of oxidative damage in AMD-affected tissues (26-28). Finally, large, randomized clinical trials have shown that high-dose antioxidant and zinc supplementation can significantly slow the progression of intermediate to advanced AMD in selected patient groups and the atrophic lesion progression toward the central macula (29-30). These findings support the hypothesis that oxidative stress is a modifiable factor influencing AMD progression.

Given the suspected role of oxidative damage in the pathogenesis and progression of dry AMD, several groups have developed models to mimic dry AMD by inducing oxidative damage (31-37). However, obtaining a versatile oxidative stress model with adequate control over rate, timing, and cell type-specificity has remained challenging. Our goal was to develop a model that allowed such control, while phenocopying key features of dry AMD. Additionally, given the critical interactions among several cell types in the eye, we wished to understand how oxidative damage in one cell type affected the health of the other cell types. To induce oxidative stress, we used D-amino acid oxidase (DAAO), a yeast enzyme that generates hydrogen peroxide when D-alanine is provided (38). This approach was possible due to the creation of a transgenic mouse with a Cre-dependent “floxed” allele of DAAO expression, termed DAAO-TG^LoxP^ (39).

To initiate expression of DAAO, the DAAO-TG^LoxP^ transgenic mouse was crossed to lines that expressed Cre in a specific cell type, either the RPE, vascular endothelial cells, or rod photoreceptors. The RPE targeted model (DAAO-RPE) demonstrated RPE degeneration, rod and cone photoreceptor degeneration, vision loss, RPE vacuolization, mitochondrial damage, complement activation, and RPE epithelial-mesenchymal transition (EMT). As these are all features of dry AMD, we used this model to test a potential AMD therapeutic, AAV8/Best1-NRF2. NRF2 is a transcription factor that induces genes that fight oxidative damage and represses those that promote inflammation. AAV8/Best1-NRF2 was previously shown to prolong vision in genetic RP models, as well as in an acute oxidative damage model (19-20, 40). It successfully prevented RPE damage in the DAAO-RPE model. In addition to damage in the RPE, DAAO-induced oxidative stress in the RPE led to both autonomous and non-autonomous degeneration, as evidenced by RPE and photoreceptor loss. In the model that targeted vascular endothelial cells expression (DAAO-BV), no significant phenotypes were observed, including no extravasation of fluorescein, RPE degeneration, or photoreceptor degeneration, suggesting that endothelial cells may exhibit greater resistance to oxidative stress under these conditions. Lastly, in the rod targeted model (DAAO-ROD), RPE degeneration occurred, without accompanying rod cell loss, at a relatively low dose of a D-amino acid. RPE cells thus appear to be more vulnerable to oxidative damage than rods, even when the source of damage is non-autonomous. Together, this study provides a novel model of oxidative damage for ocular disease, and highlights differential cell type vulnerability to oxidative stress in vivo, with RPE cells appearing especially sensitive, relative to photoreceptors and vascular endothelial cells.

## Results

### Targeting oxidative stress to the RPE using the action of DAAO

We used a chemogenetic system based on the DAAO gene from a yeast, *Rhodotorula gracilis*, to enzymatically induce oxidative damage (41). DAAO uses D-amino acids as substrates and produces hydrogen peroxide as a byproduct (Fig. 1A). The DAAO allele used here has a fusion partner, HyPer, which serves as a reporter of transgene expression independent of oxidative damage, as Hyper includes GFP sequences detectable by anti-GFP antibodies (42). In addition, HyPer is a genetically-encoded biosensor that specifically detects hydrogen peroxide, which is a stable reactive oxygen species (33). A transgenic mouse with a Cre-conditional allele of HyPer-DAAO enables cell type-specific expression when crossed with appropriate Cre driver lines (39, 43) (Fig. 1B). After Cre-mediated recombination, the CAG promoter drives HyPer-DAAO expression. D-amino acids are not naturally abundant in most mammalian tissues and can be supplied in the drinking water to activate DAAO catalysis and generate hydrogen peroxide in target tissues. This allows for control of the timing of onset of damage, as well as the pace of damage, by choice of the concentration of D-amino acids in the drinking water.

**Fig. 1:**
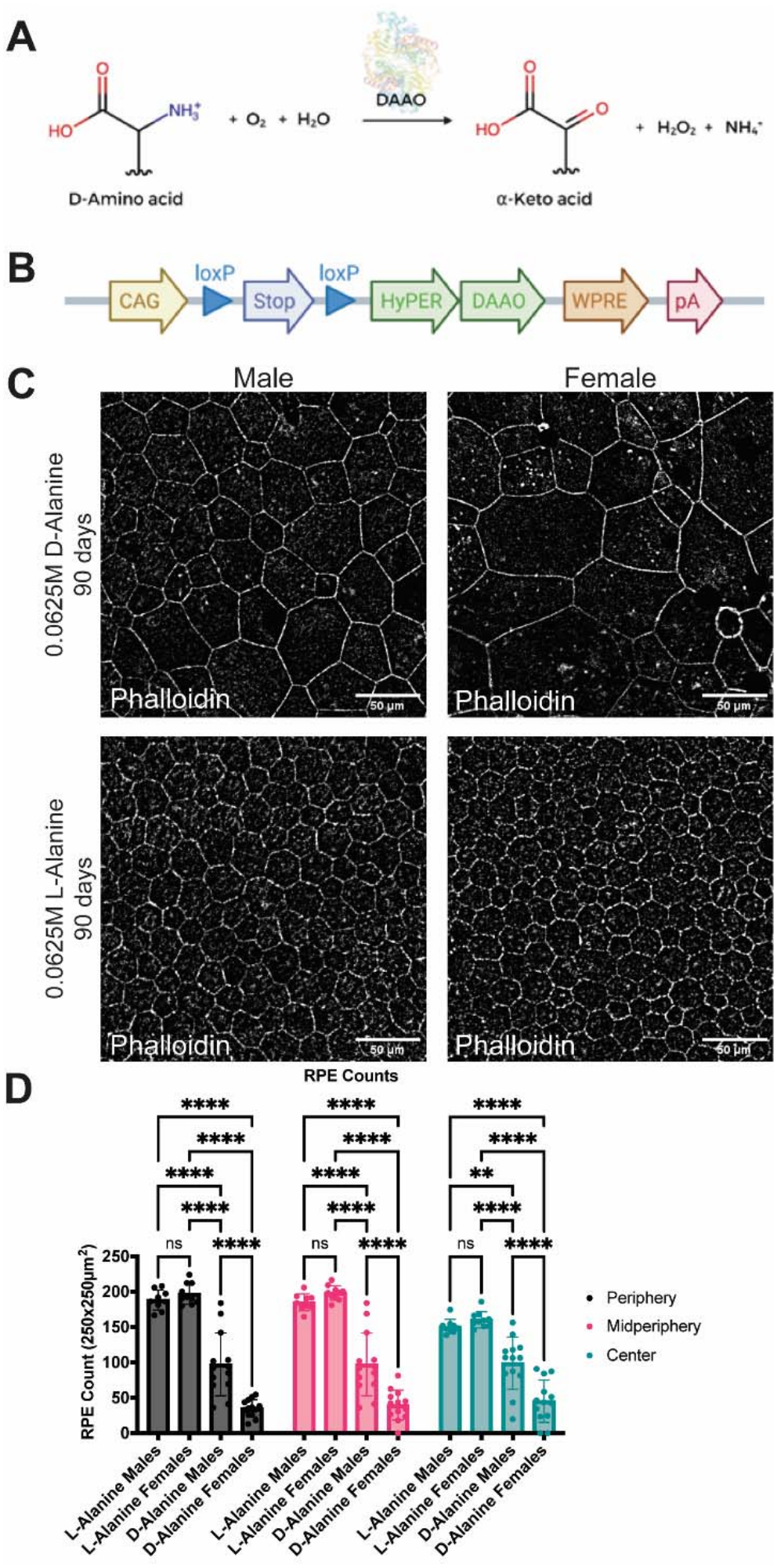
Oxidative stress targeted to RPE cells. (A) Enzymatic reaction carried out by DAAO converting D-amino acids into alpha-keto acids and producing hydrogen peroxide as a byproduct. (B) HyPer-DAAO-LoxP transgene inserted into the Rosa26 locus. R. gracilis DAAO was used and was fused to HyPer3, a GFP-based hydrogen peroxide sensor. Expression was driven by the CAG promoter after Cre-mediated recombination (C) RPE flatmounts stained with phalloidin-647 (Scale Bar = 50 µm) (D) Quantification of RPE counts per 250 x 250 µm2 area (see Methods). Data displayed as mean ± SD. Two-way ANOVA, (D-Alanine Males: n = 13, D-alanine Females: n = 13, L-Alanine Males: n = 9, L-Alanine Females: n = 10), ns = not significant, *p < 0.05, **p < 0.01, ***p < 0.001, ****p < 0.0001.

We first targeted RPE cells as they are believed to be the first cell type to degenerate in dry AMD (44). HyPer-DAAO-LoxP animals (referred to hereafter as DAAO mice) were crossed to RPE65creERT2 mice and injected with tamoxifen to activate Cre, which led to RPE specific DAAO expression (DAAO-RPE mice) (SI Appendix, Fig. S1). Titration of the level of D-alanine in the drinking water was initially carried out using a behavioral assay for vision, which revealed a sharp threshold for loss of visual acuity within one day of D-alanine administration at concentrations above 0.0875M (Fig. S2). A dose of 0.0625M was thus chosen to avoid a rapid loss of vision, as many diseases that affect vision progress fairly slowly. Several features of vision and retinal health were assessed over 90 days at this dose, with a slow decline observed in multiple assays. As a control, L-alanine was used as it does not serve as a substrate for DAAO. L-alanine was delivered to mice of the same genotype as those that were fed D-alanine, and thus serves as a control for Cre and DAAO expression, as well as tamoxifen injection. CellROX staining confirmed oxidative stress with D-alanine treatment which was absent in the L-alanine control (Fig. S1C).

The effects of D-alanine treatment on RPE cells in DAAO-RPE mice were examined in RPE flatmounts. RPE morphology and cell number can be assessed by immunohistochemistry (IHC) for phalloidin, which outlines RPE cells (Fig. 1C). There were areas almost devoid of RPE cells in animals treated with D-alanine, while other areas were less impacted. Interestingly, RPE flatmounts revealed a sex-dependent difference, with females more affected than males, which was evident across the entire RPE flatmount: center, midperiphery and periphery (Fig. 1D). As RPE cells normally form a regular lattice of hexagonal cells, shape measurements were made, which showed reduced hexagonality and increased eccentricity in D-alanine treated animals compared to L-alanine controls (Fig. S3). To assess effects on blood vessels, which can be damaged in ocular diseases, injection of fluorescein was carried out. Using in-life imaging via fundus fluorescein angiography (FFA), we observed fluorescein within the retina, potentially indicating vessel leakage and/or a window defect due to RPE damage. An assay for vessel leakage was conducted by injection of sulfo-NHS-biotin. Biotin was detected in areas of the retina with severe RPE degeneration (Fig. S4-5).

Several additional imaging and histological assays were carried out to detect other types of damage. Optical coherence tomography (OCT) is an in-life imaging assay that provides an overall view of eye structure. The layers of the retina, including the outer nuclear layer (ONL), where photoreceptors reside, can be measured using OCT. As rod photoreceptors are 95% of the cells in this layer, ONL thickness primarily reflects rod cell number. Treatment with D-alanine showed a thinning of the ONL relative to treatment with L-alanine. In addition, OCT can show hyperreflective foci (HRF). HRF were observed in the D-alanine treated animals near the external limiting membrane/ellipsoid zone, but no HRF were observed in L-alanine treated controls (Fig. 2A, Fig. S6). The identity of HRF is debated in the field, with possible origins including activated microglia, melanophages (pigmented microglia from RPE phagocytosis), or RPE cells undergoing epithelial-mesenchymal transition (EMT) (45-46). While OCT alone cannot distinguish among these possibilities, markers of microglia activation can at least partially address this question. Expression of iNOS, a marker for proinflammatory M1 microglial activation, and CD68, a phagocytic marker that is upregulated in activated microglia, was thus assessed. Immunofluorescent staining revealed iNOS+/CD68+/Iba1+ cells in the subretinal space, indicating infiltration of activated microglia, which may contribute to HRF (Fig. S7). Additionally, H&E stained sections revealed pigmented, Iba1-negative cells in the subretinal space, suggesting RPE cells undergoing EMT as another potential source of HRF (Fig. S8-9). Animals treated with D-alanine for an extended period of time of 9 months exhibited a more severe phenotype, apart from 1 outlier which showed little to no degeneration (Fig. S10). Female mice treated with D-alanine exhibited more severe phenotypes in these stainings than their male counterparts, agreeing with the sex-dependent difference observed in the RPE flatmounts (Fig. 2B).

**Fig. 2:**
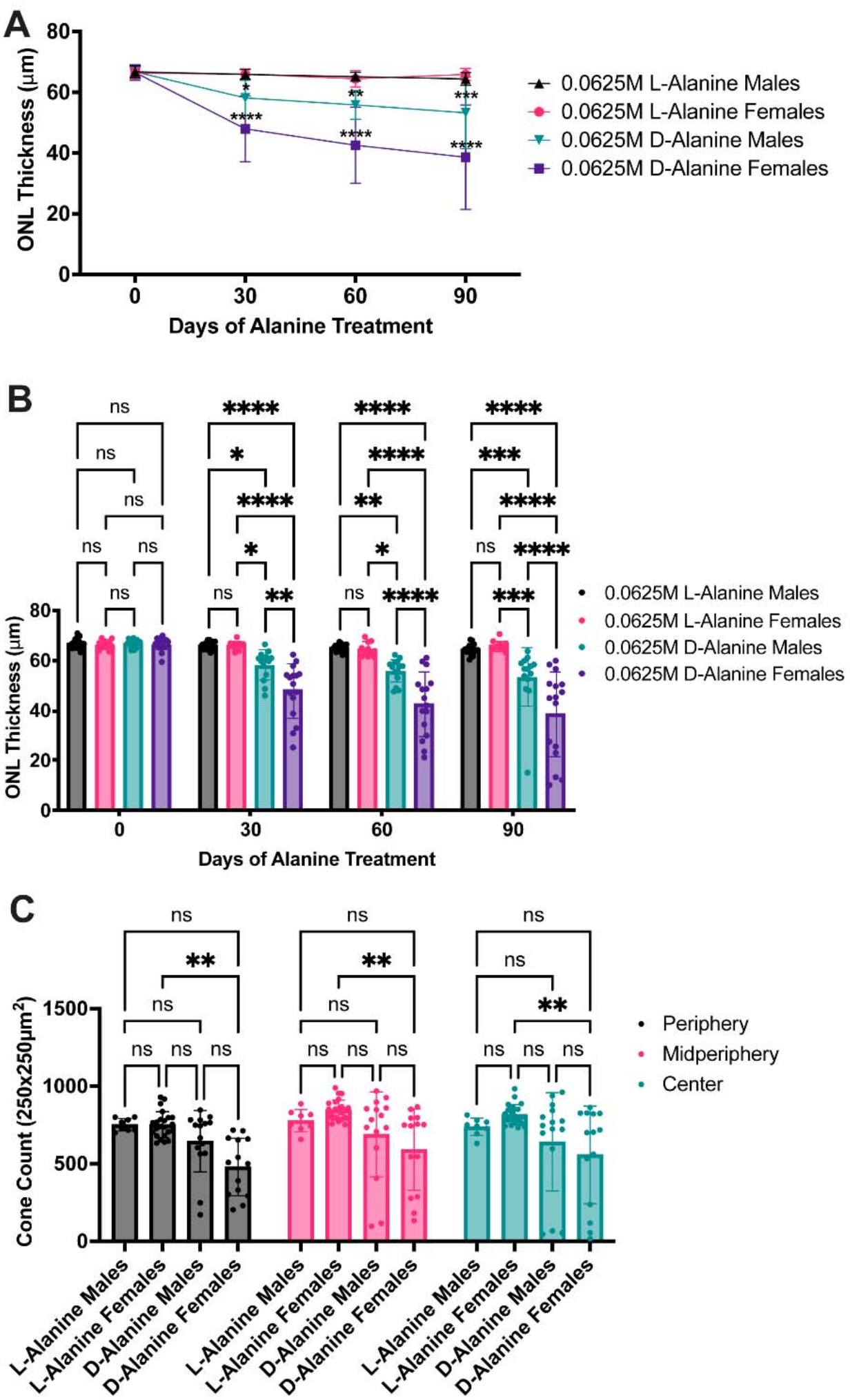
ONL thickness and cone counts in DAAO-RPE model. DAAO-RPE mice were treated with 0.0625M L-alanine or D-alanine for 90 days and ONL thickness was measured by OCT at 30 day timepoints. Cone counts were made after 90 days of 0.0625M alanine treatment (A) XY plot of ONL thickness. Data displayed as mean ± SD. (B) Grouped bar graph of ONL thickness. Data displayed as mean ± SD. Two-way ANOVA, (D-Alanine Males: n = 14, D-alanine Females: n = 16, L-Alanine Males: n = 17, L-Alanine Females: n = 11). (C) Cone counts from retinal flatmounts stained with cone arrestin ISH probes . Data displayed as mean ± SD. Two-way ANOVA, (D-Alanine Males: n = 15, D-alanine Females: n = 14, L-Alanine Males: n = 8, L-Alanine Females: n = 23), ns = not significant, *p < 0.05, **p < 0.01, ***p < 0.001, ****p < 0.0001.

In addition to assessing ONL thickness as an indication of rod photoreceptor degeneration, cone number was assessed using hybridization chain reaction in situ hybridization (ISH) on retinal flatmounts for the cone marker, cone arrestin. Cone loss was observed in eyes with severe RPE and rod degeneration (Fig. 2C, Fig. S11). This finding indicates that cones can degenerate in this model, and that cone degeneration occurs after RPE and rod degeneration, as it was only observed in eyes with severe rod loss.

To assess whether vision was affected, two assays were carried out for function: the optomotor assay and electroretinography (ERG). Optomotor assays can detect changes in visual acuity. This assay showed a modest loss of visual acuity after 90 days of treatment with 0.0625M D-alanine (Fig. 3A-B). Mice treated with higher doses of D-alanine (0.1M) lost their visual acuity after just one day, suggesting that there is a sharp threshold of oxidative damage that RPE cells can tolerate before losing function (Fig. S2). Vision loss and degeneration were not specific to only one D-amino acid. D-Methionine and D-Norvaline also produced similar phenotypes, with faster onset (Fig. S12). This accelerated degeneration may reflect differences in bioavailability or transporter preferences that allow certain D-amino acids to enter cells more readily than others (47). ERGs also showed an effect on vision, with D-alanine treated animals having reduced ERG signals compared to the L-alanine controls (Fig. 3C-D, Fig. S13).

**Fig. 3:**
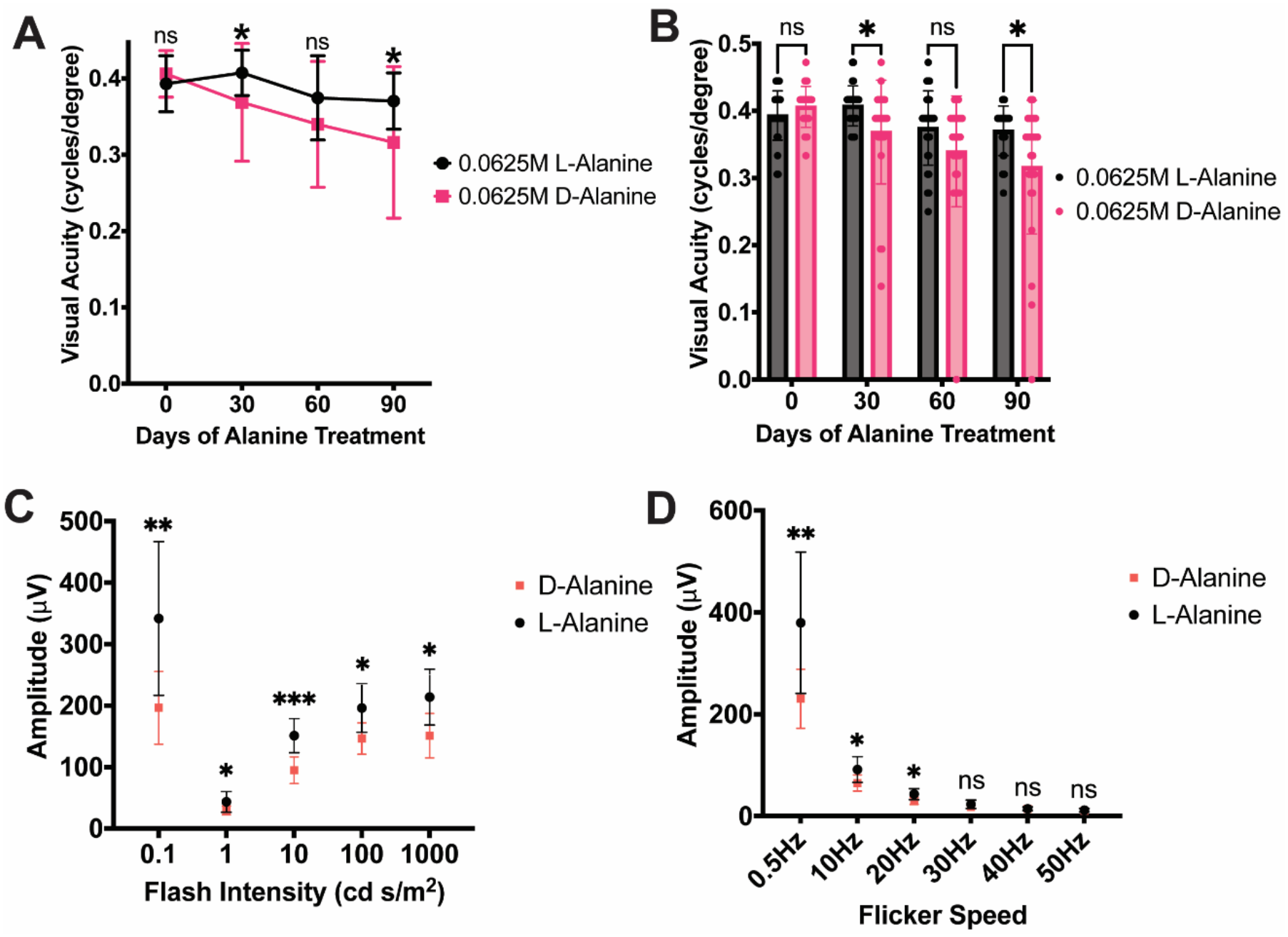
Optomotor assay and ERG of DAAO-RPE mice. Visual acuity of DAAO-RPE animals treated with 0.0625M D-alanine or L-alanine for 0, 30, 60 or 90 days measured by the optomotor assay. (A) XY plot of visual acuity. Data displayed as mean ± SD. (B) Grouped bar charts showing individual values. Data displayed as mean ± SD. Two-way ANOVA, (D-Alanine: n = 26, L-Alanine: n = 27), ns = not significant, *p < 0.05, **p < 0.01, ***p < 0.001, ****p < 0.0001. (C) b-wave amplitudes from scotopic and photopic ERG. (D) Peak-to-trough amplitudes from flicker ERG. Data displayed as mean ± SD. Multiple t-test, (D-Alanine: n = 23, L-Alanine: n = 23), ns = not significant, *p < 0.05, **p < 0.01, ***p < 0.001, ****p < 0.0001.

To examine structural changes in the RPE, transmission electron microscopy (TEM) was carried out. These images revealed clear D-alanine dependent abnormalities in the RPE, including disorganized and thinned basal infoldings, mitochondrial damage, and vacuolization, indicative of RPE stress (48-50) (Fig. 4B-C). Scanning EM (SEM) imaging demonstrated that RPE cells were swollen and detached from the epithelial monolayer, consistent with EMT (Fig. 4A). This interpretation was supported by H&E stains and bright field images showing pigmented cells in the subretinal space (Fig. S8-9).

**Fig. 4:**
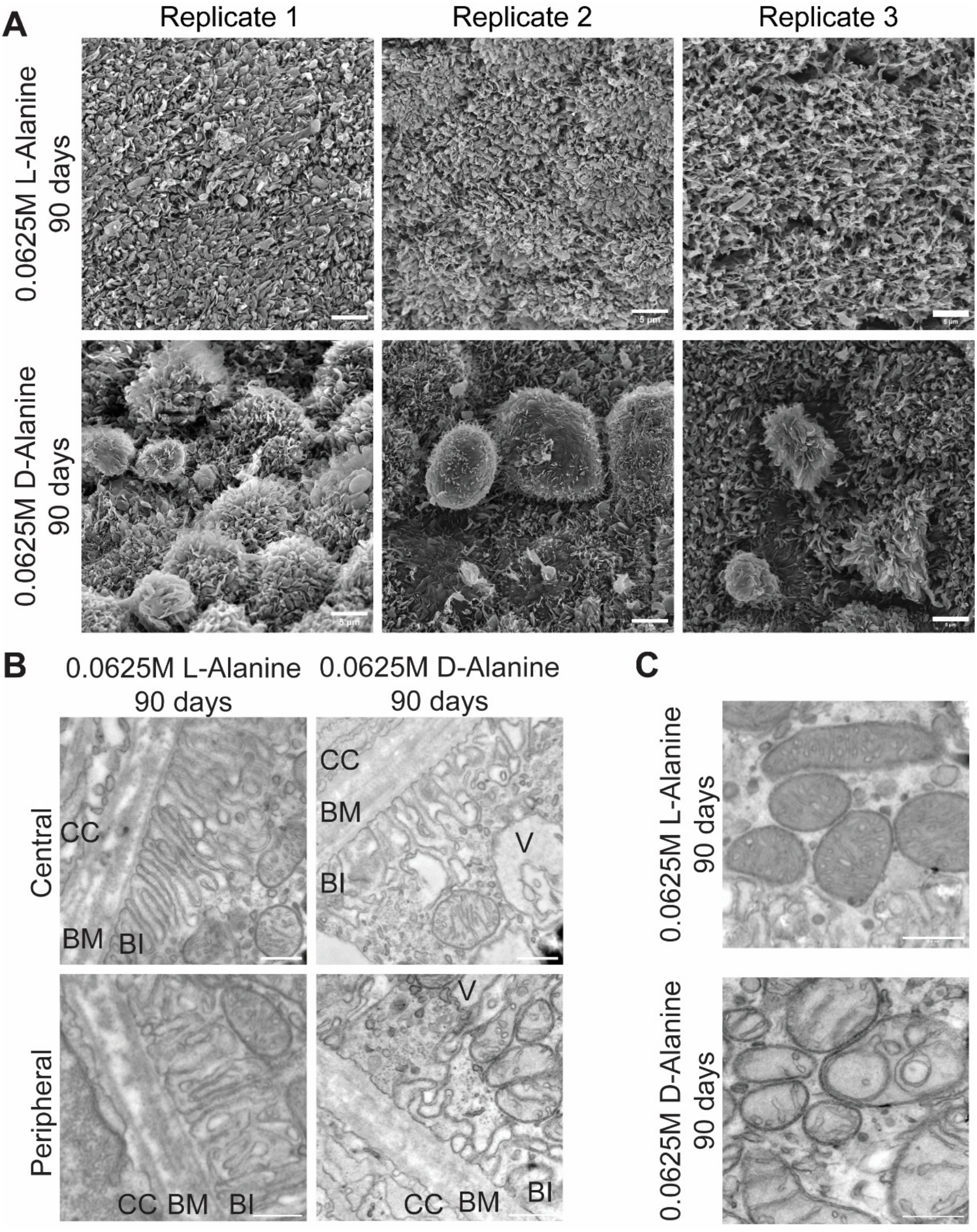
EM analysis of DAAO-RPE mice. (A) SEM images of DAAO-RPE mice treated with 0.0625M L-alanine (Top) or D-alanine (Bottom) for 90 days. Each column is a different biological replicate. (D-Alanine: n = 3, L-Alanine: n = 3). (Scale Bar = 5 µm). (B) TEM images of the basal side of RPE cells from DAAO-RPE mice treated with 0.0625M L-alanine or D-alanine for 90 days showing reduced basal infoldings and the presence of vacuoles. CC = choriocapillaris, BM = Bruch’s membrane, BI = basal infoldings, V = vacuole (Scale Bar = 500 nm), (D-Alanine: n = 2, L-alanine: n = 2). (C) TEM images of RPE mitochondria from DAAO-RPE mice treated with 0.0625M L-alanine or D-alanine for 90 days (Scale Bar = 500 nm)

**Fig. 5:**
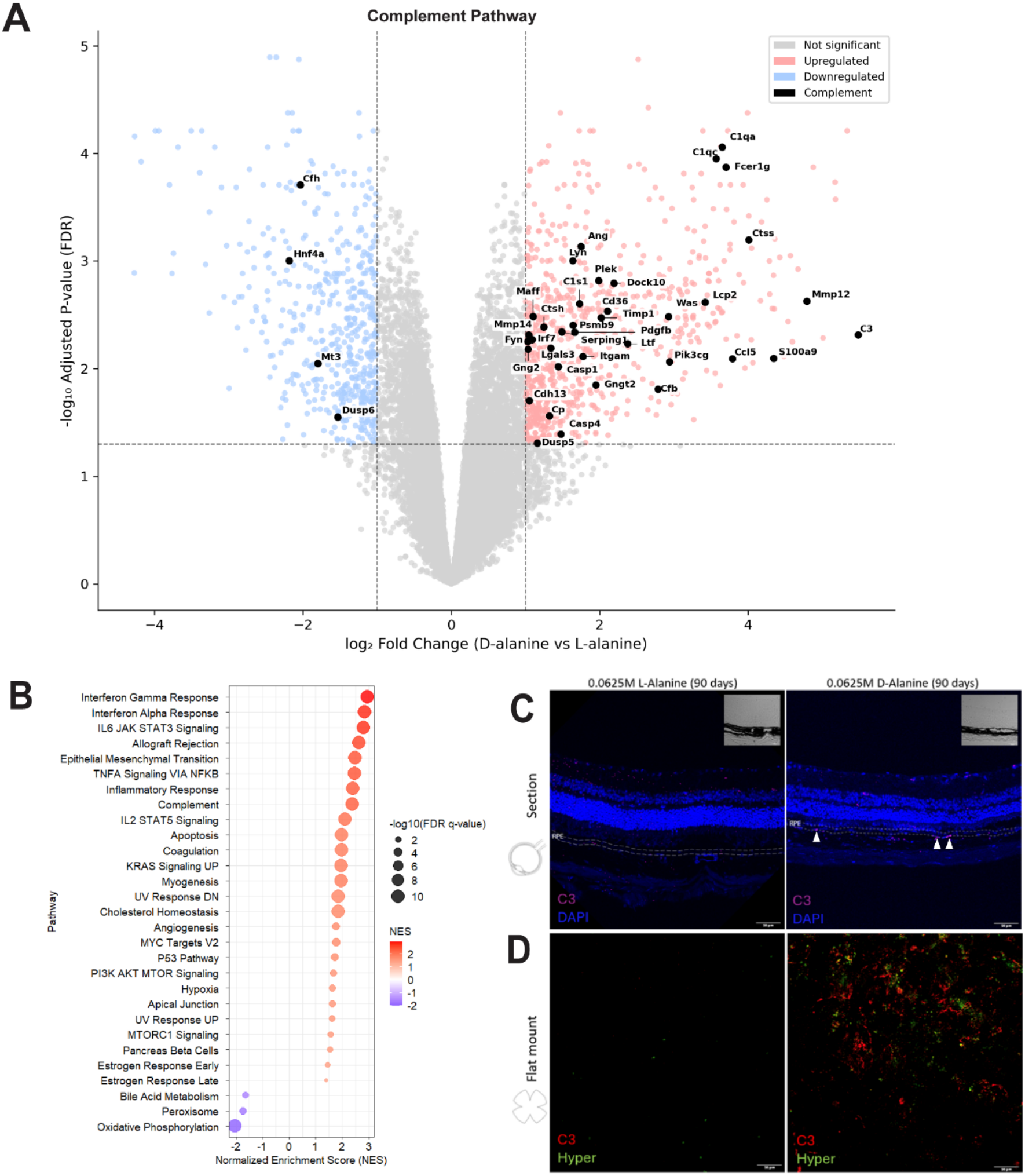
Bulk RNA-seq of RPE and C3 staining from DAAO-RPE mice. (A-B) RNA-seq was performed on DAAO-RPE animals treated with 0.0625M D- or L-alanine for 91 days. (A) Volcano plot showing differentially expressed genes in the complement pathway, marked in red (MSigDB v2024.1.Mm). Genes upregulated with D-alanine treatment relative to L-alanine control are displayed on the right and genes upregulated in the L-alanine control are displayed on the left. (B) GSEA plot showing differentially expressed pathways. (D-Alanine: n = 5, L-Alanine: n=5). (C-D) C3 immunostaining in the retina of DAAO-RPE mice treated with D- or L-alanine. (C) Retinal cross-sections from animals treated with 0.0625 M L-alanine (left) or D-alanine (right) for 90 days, stained for C3 (magenta) and DAPI (blue). Insets show the corresponding bright-field images. (D) RPE flat-mount images from animals treated with 0.0625 M L-alanine (left) or D-alanine (right) for 90 days, showing C3 immunostaining (red) and HyPer signal (green). Scale bar = 50 µm.

Bulk RNA-seq of the RPE revealed distinct transcriptional differences between D- and L-alanine treated animals. No RNAs specific to the retina or choroid were seen, indicating little or no contamination by these tissues. However, microglia markers were detected, indicating that microglia were captured along with the RPE. Gene set enrichment analysis (GSEA) revealed several up- and down-regulated pathways, including immune pathways, oxidative phosphorylation, and EMT related pathways (Fig. 5A-B, Fig. S14). The upregulation of EMT and immune pathways, including the complement pathway, aligns with established findings in AMD (51-52). AMD genetics have strongly indicated dysregulation of complement activation. The immune signature also aligns with our histological finding of activated microglia infiltrating the subretinal space (53) (Fig. S7). The upregulation of both C1q and C3 is consistent with complement activation in response to oxidative stress and retinal injury. Increased C3 RNA may indicate amplification of the complement response. Anti-C3 staining revealed C3 protein on the basal side of the RPE in the D-alanine samples, which was absent in L-alanine controls (Fig. 5C-D). Additionally, GSEA revealed strong enrichment of type I and type II interferon-response pathways, represented by the interferon alpha (IFN-α) and interferon gamma (IFN-γ) response pathways, respectively. The enrichment of the type I interferon response is consistent with possible involvement of cGAS-STING signaling, which has been implicated in AMD pathogenesis (54). cGAS-STING signaling has also been reported to induce IL-6 and downstream JAK-STAT3 signaling in other disease contexts, which may be relevant to the IL-6/JAK-STAT3 pathway enrichment observed in the D-alanine samples (55-56). Interestingly, RNA for Sting1 also was upregulated in the D-alanine samples. Together, these findings support the presence of a pro-inflammatory environment with complement activation. The increase in EMT gene expression agrees with the findings from the SEM, H&E stains, and bright field images, which revealed RPE cell rounding and migration into the subretinal space. Likewise, the downregulation in oxidative phosphorylation gene expression is consistent with the mitochondrial damage observed by TEM.

### AAV8/BEST1-NRF2 prevents RPE degeneration in the DAAO-RPE model

We previously developed an AAV expressing NRF2, a key transcriptional regulator of oxidative stress and inflammation. AAV using an RPE-specific promoter, BEST1 (AAV8/BEST1-NRF2), has been shown to protect the RPE, photoreceptors, blood vessels, as well as vision, in RP models of inherited retinal degeneration and in an acute oxidative damage model, the sodium iodate model. (19-20, 40). This vector was thus tested in the DAAO-RPE model. Robust RPE preservation in AAV8/BEST1-NRF2 treated eyes compared to contralateral eyes injected with a control virus was observed (Fig. 6A-B). These findings show that NRF2 overexpression can prevent RPE degeneration in the DAAO oxidative stress model and that this model is useful for therapeutic discovery.

**Fig. 6:**
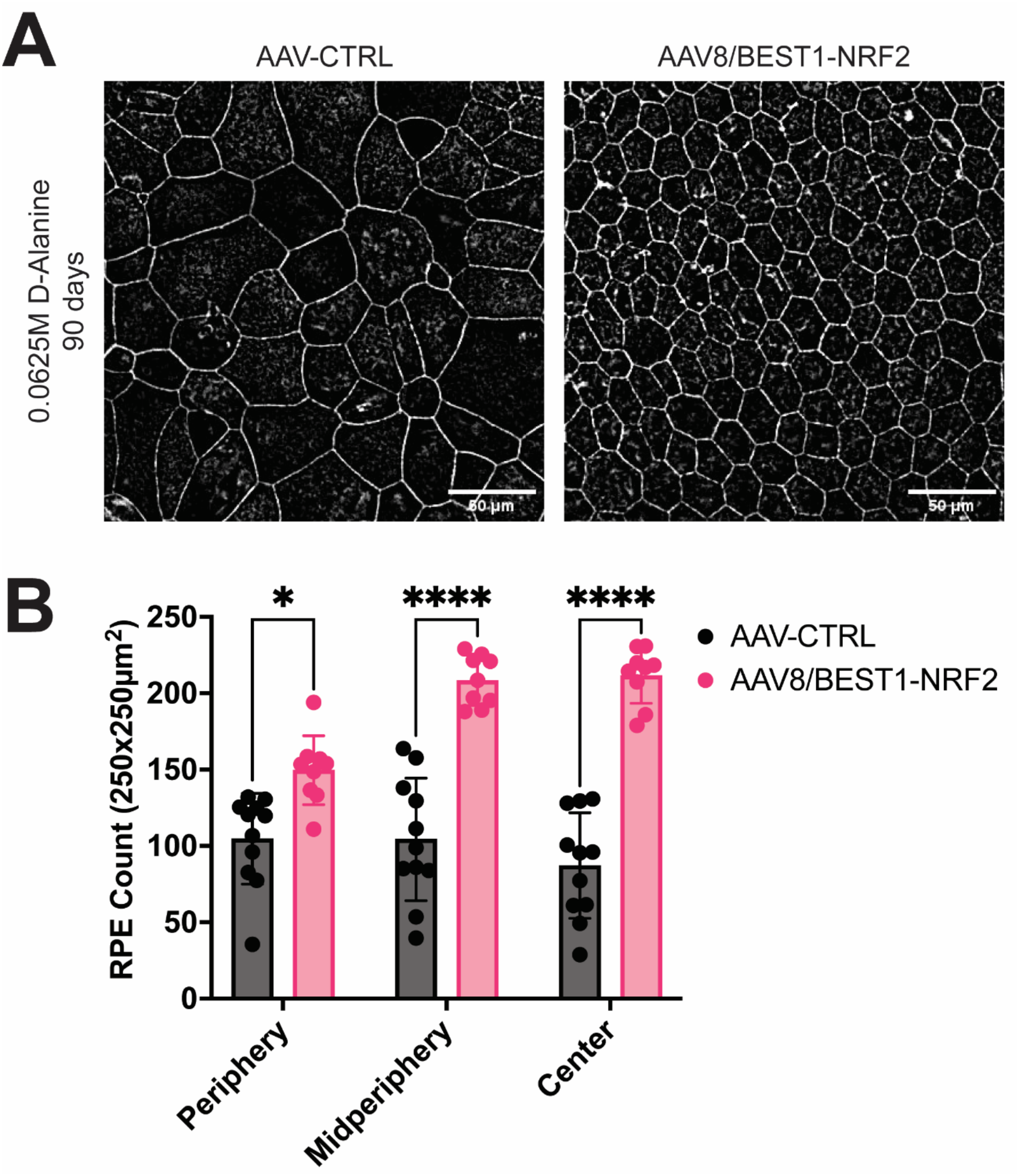
Test of AAV8/BEST1-NRF2 in DAAO-RPE mice. (A) Phalloidin stained RPE flatmounts of eyes injected with AAV8/BEST1-NRF2 plus AAV8-hRedOpsin-mCherry (as a tracer virus) or an AAV-CTRL virus plus AAV-hRedOpsin tracer in the contralateral eye i.e. same mouse. Subretinal injections were performed at P0 and animals were treated with 0.0625M D-alanine. (Scale Bar = 50 µm). (B) Quantification of RPE counts. Data displayed as mean ± SD. Two-way ANOVA, (AAV-CTRL: n = 9, AAV8/BEST1-NRF2: n = 11), ns = not significant, *p < 0.05, **p < 0.01, ***p < 0.001, ****p < 0.0001.

### Assessing the impact of targeted oxidative stress in vascular endothelial cells

One value of this platform is the ability to target the various cell types in the eye thought to play a role in disease initiation or progression, with the goal of observing autonomous vs non-autonomous effects of oxidative damage. Several reports have suggested that blood vessel degeneration precedes RPE degeneration in AMD (57-59). The expression of DAAO in vascular endothelial cells was thus tested, by crossing the DAAO transgenic mouse with Tie2Cre animals, with Cre expressed in endothelial cells. This resulted in HyPer-DAAO expression in two critical vasculatures, the choriocapillaris, which supplies the RPE and photoreceptors, and the intraretinal blood vessels, which supply the inner retina (Fig. S15). The expression of HyPer-DAAO in the vasculature was confirmed using immunofluorescent staining with anti-GFP antibody. Oxidative damage was assessed using the oxidative damage marker, 8-Hydroxyguanosine (8-OHdG), which showed damage in the choriocapillaris (Fig. S16-17). However, no vision loss, assessed by optomotor or ERG testing, no ONL thinning or photoreceptor degeneration measured by OCT, no extravasation of fluorescein, and no RPE degeneration were observed (Fig. 7, Fig. S18-22). A higher concentration of D-alanine of 0.75M was also tested (Fig. S23). However, this concentration was lethal, presumably due to expression in vital vasculature, as shown previously by Das et al., (2025) (43).

**Fig. 7:**
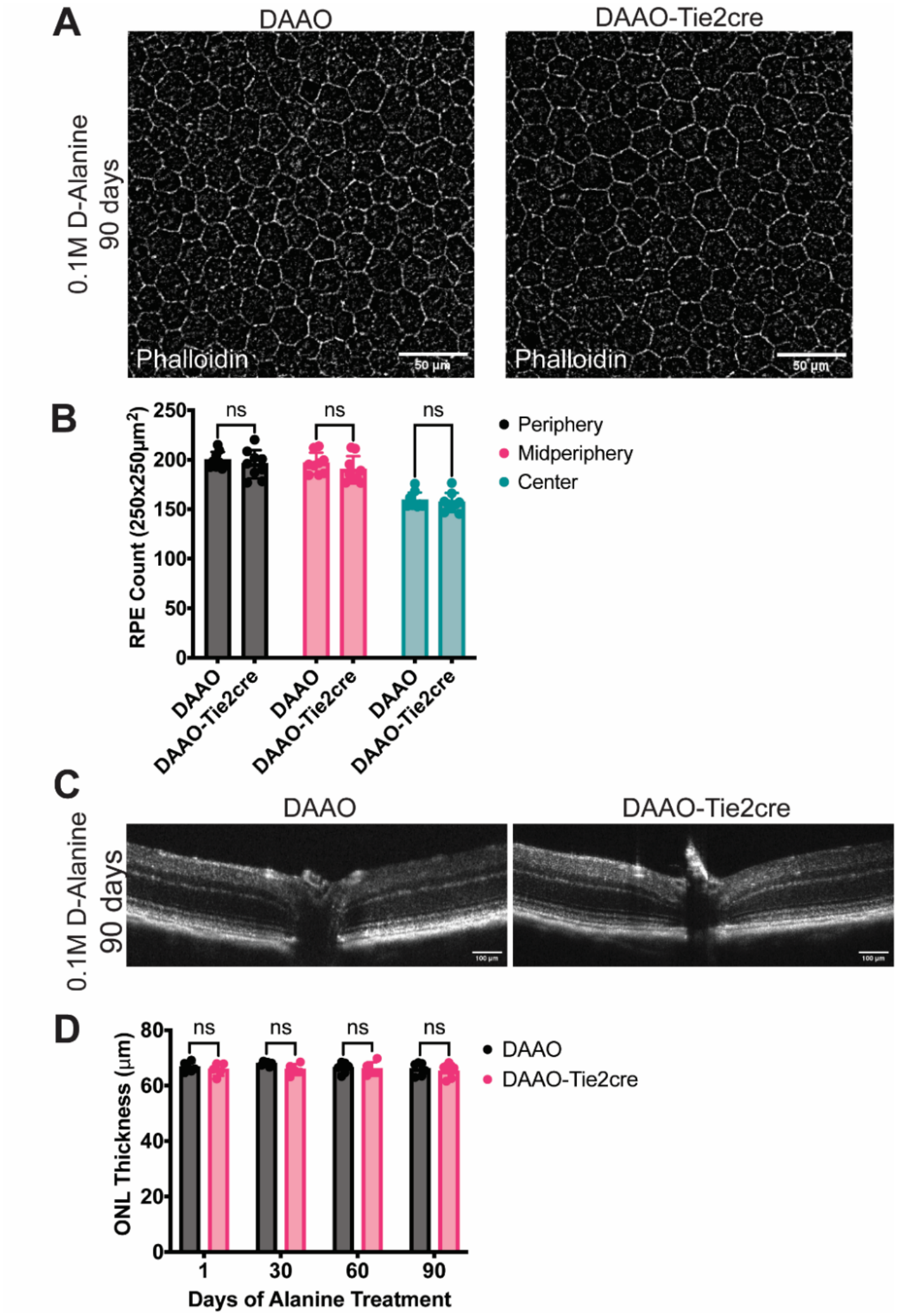
DAAO expression in vascular endothelial cells and assay of RPE and rod cells. (A) Phalloidin stained RPE flatmount images of DAAO-Tie2cre or DAAO only animals treated with 0.1M D-alanine for 90 days. (Scale Bar = 50 µm). Zoomed images are from the midperiphery. (B) Quantification of RPE counts per 250 x 250 µm2 area and eccentricity. Data displayed as mean ± SD. Two-way ANOVA, (DAAO: n = 9, DAAO-Tie2cre: n = 9), ns = not significant, *p < 0.05, **p < 0.01, ***p < 0.001, ****p < 0.0001. (C) Examples of OCT images (Scale Bar = 100 µm) (D) Quantification of ONL thickness from OCT images. Data displayed as mean ± SD. Two-way ANOVA, (DAAO: n = 6, DAAO-Tie2cre: n = 5), ns = not significant, *p < 0.05, **p < 0.01, ***p < 0.001, ****p < 0.0001.

### Evaluating the effects of oxidative stress in rod photoreceptors

Rod photoreceptors naturally degenerate with age (47-48). One rod-mediated function, adaptation to dim light, is the first functional loss observed in AMD (60). To test the effect of oxidative damage in rods, DAAO mice were crossed with Rho-iCre animals, which use the rhodopsin regulatory region to drive Cre expression in rods. Expression of DAAO was confirmed to be localized to the photoreceptor layer by anti-GFP staining and oxidative damage with D-alanine treatment was confirmed with CellROX stains (Fig. S24). When oxidative damage was induced in rods, a higher dose of 0.1M was initially used to assess whether any phenotypes would appear. Notably, no vision loss, ONL thinning, or extravasation of fluorescein were observed (Fig. S25-28, Fig. 8A-D). Interestingly, RPE degeneration specifically in the central region was observed, despite the absence of rod degeneration. Treatment with higher concentrations of D-alanine (0.75M) resulted in vision loss along with degeneration of both the RPE and rod photoreceptors (Fig. S29-30).

**Fig. 8:**
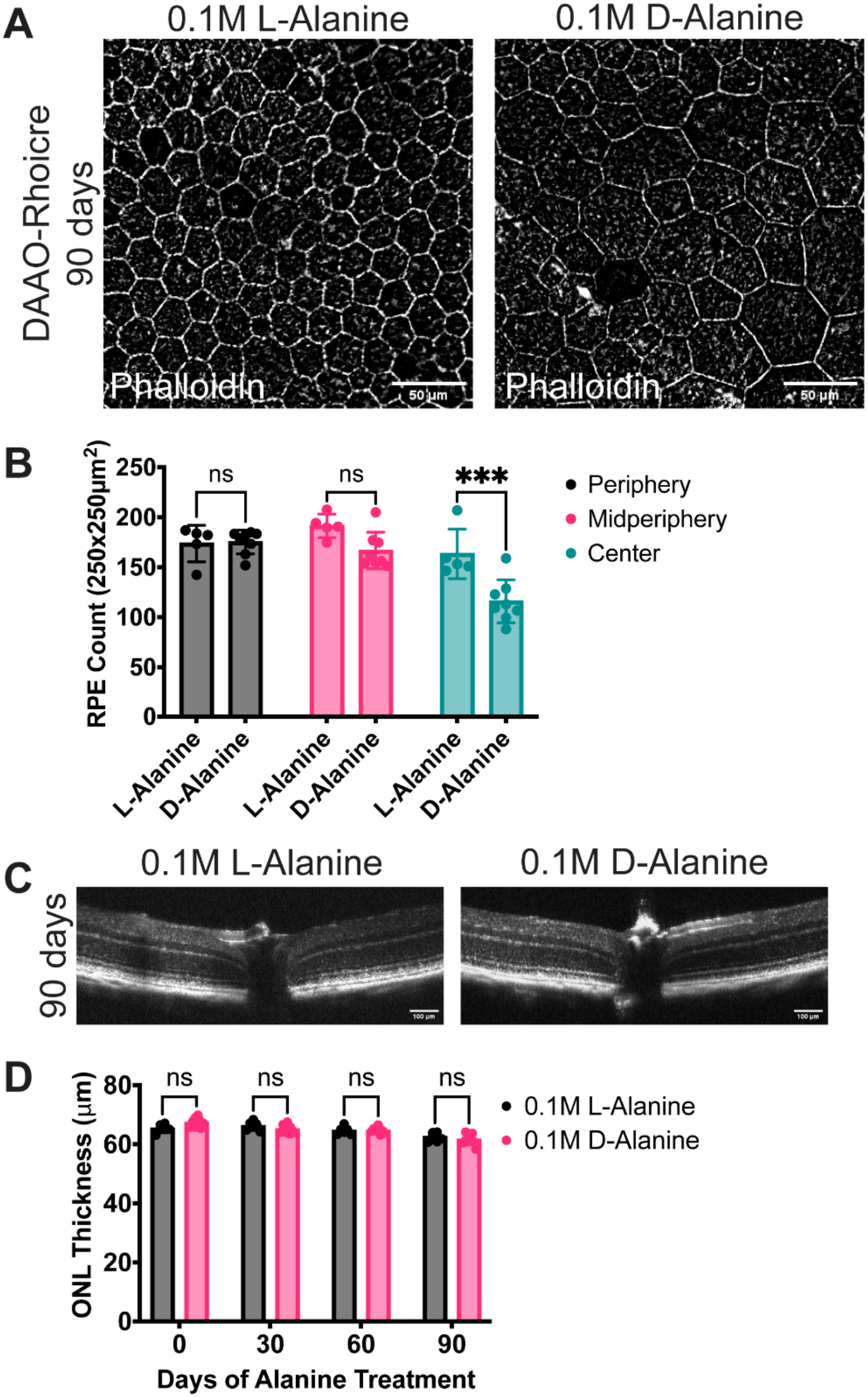
Assays of RPE and retinal structure in DAAO-ROD mice. A) Phalloidin stained RPE flatmount images of DAAO-ROD animals treated with 0.1M D- or L-alanine for 90 days. (Scale Bar = 50 µm). Zoomed images are from the center (B) Quantification of RPE counts per 250 x 250 µm2 area and eccentricity. Data displayed as mean ± SD. Two-way ANOVA, (D-Alanine: n = 8, L-Alanine: n = 5), ns = not significant, *p < 0.05, **p < 0.01, ***p < 0.001, ****p < 0.0001. (C) Examples of OCT images (Scale Bar = 100 µm) (D) Quantification of ONL thickness from OCT images. Data displayed as mean ± SD. Two-way ANOVA, (D-Alanine: n = 8, L-Alanine: n = 6), ns = not significant, *p < 0.05, **p < 0.01, ***p < 0.001, ****p < 0.0001.

## Discussion

Dry AMD research and therapeutic development remain challenging in part due to the lack of an accurate disease model (61). In particular, the absence of a macula in most mammals, or other experimental animals, create difficulties when looking at diseases of the macula. The fact that aging is the major risk factor, and genetics has not shown a simple monogenic inheritance pattern, add to the difficulty. It is clearly a complex disorder influenced by multiple genetic, environmental, and metabolic factors (2-3, 22-25). Among these, oxidative damage is one of the most well-supported drivers of dry AMD (44, 62-67). While several groups have created models to phenocopy the disease by inducing oxidative stress (31-37), these methods often lack precise control over the rate, timing, and cell type-specificity. The chemogenetic DAAO-based approach described here addresses some of these limitations. Expression of DAAO is gated by the Cre-lox system, enabling cell type-specific generation of oxidative stress. The method allows investigation of cell type-specific vulnerabilities and differentiation between autonomous and non-autonomous effects of oxidative damage. Traditional knockout models offer limited temporal control, and acute models, e.g. sodium iodate injection, lack cell type-specificity and do not mimic the type of chronic oxidative stress of AMD and other degenerative disorders.

We found that different levels of D-alanine allowed for tunable rates and extent of pathology, increasing the versatility of the model. Regarding the vulnerabilities of specific cell types to oxidative damage, RPE degeneration was readily observed when oxidative damage was generated within the RPE, indicating an autonomous response. Notably, the degeneration of rod and cone photoreceptors also was seen, indicating non-autonomous effects on neighboring cells. In the most severe areas of degeneration, tracer extravasation into the retina was seen, indicating potential damage to vessels and/or the blood retinal barrier. As hydrogen peroxide is a small lipophilic molecule, it is plausible that the hydrogen peroxide generated in the RPE might directly affect neighboring cells (42). However, as discussed below, the lack of sensitivity of rods to autonomous DAAO expression argues against this possibility for rod photoreceptors. Interestingly, a sex-dependent difference in degeneration of RPE and photoreceptors was found, with female mice exhibiting more severe damage following D-alanine treatment than their male counterparts. This finding aligns with human epidemiological studies reporting higher AMD prevalence in women than men across all age groups (68-69). However, this difference could also be caused by differences in water intake volume or pace, and further investigation is required to make this conclusion. Visual function was also impaired, with decreased visual acuity in the optomotor assay and reduced ERG responses with D-alanine treatment. Additionally, cone degeneration in this model appears to happen after RPE and rod degeneration, as it was only observed in eyes with severe rod loss, further resembling AMD (70-71).

We also examined ultrastructural and molecular changes of the RPE using EM and RNA-seq. RPE vacuolization, disorganization or loss of basal infoldings, and mitochondrial damage were observed. These are all phenotypes seen in AMD tissue (48-50). Transcriptomic analysis also revealed evidence of changes relevant to AMD. There was downregulation of oxidative phosphorylation genes, consistent with mitochondrial dysfunction and damage in AMD (72). However, mitochondrial function was not tested and requires further investigation. Differential expression of EMT-related genes, with both loss of epithelial markers, e.g. claudin-1, and gain of mesenchymal character, e.g. type 1 collagen genes, col1a1 and col1a2, also were observed. These RNA changes support the observations of the imaging studies, showing pigmented cells in the subretinal space, as well as the HRF. Additional cellular and molecular changes regarding immune cell activation/recruitment were seen in the transcriptomic data and tissue analyses. Cells stained for microglia markers, iNOS+/CD68+/Iba1+, were observed on the apical side of the RPE, only in the D-alanine samples. The RNA analyses showed upregulation of the complement genes, C1q, C4a, C4b and C3, which are highly expressed in activated immune cells, with C3 being a common node for all arms of the complement pathway. The C1q proteins form a complex that can opsonize invading pathogens or compromised host cells, signaling that they should be removed by phagocytosis (73-74). The upregulation of the C1q genes, along with C4a and C4b, might indicate that the RPE is signaling to the immune system that tissue damage is present and that cellular debris needs to be cleared. The changes in genes of the complement pathway provide evidence of the relevance of the DAAO model for AMD, as complement activation is known to play a role in AMD pathology. A genetic variant of a complement inhibitor, CFH, is one of the strongest genetic risk factors for AMD, and additional variants in other complement components also increase AMD risk (52, 75). Interestingly, CFH was downregulated in the D-alanine samples, indicating a risk of complement activation, similar to the situation in AMD, while another complement regulator, Cfi, was upregulated. These two factors work together to control activation of C3 (76). Blood and tissue samples from AMD patients show elevated levels of C3 and C5, and emerging complement targeted therapies that inhibit these proteins have shown promise in slowing disease progression, although long term safety remains under evaluation (7-8, 77). Anti-C3 staining confirmed increased C3 protein in D-alanine treated animals, supporting the RNA-seq findings. However, further studies are required to establish causality. Additionally, IFN-α and IFN-γ response pathways were enriched, suggesting activation of both type I and type II interferon signaling. IFN-γ signaling has experimentally been linked to RPE stress and degeneration, while activation of the type I interferon response pathway is consistent with possible involvement of cGAS-STING signaling, an emerging potential contributor to AMD pathogenesis. cGAS protein levels and STING RNA expression have been reported to be elevated in the RPE and macula of patients with dry AMD, respectively (78-80). In this model, mitochondrial damage may release mitochondrial DNA into the cytosol and activate cGAS-STING and downstream type I interferon and inflammatory signaling.

The results from targeting the vasculature and rod photoreceptors with DAAO expression were both interesting and surprising. Oxidative damage targeted to endothelial cells did not result in any detectable phenotype; no degeneration was observed in any retinal cell type, and visual function was not impaired. Increasing the D-alanine concentration to 0.75M was counter-productive due to lethality, likely stemming from vascular toxicity (43). The absence of a phenotype in DAAO-BV mice does not rule out a role for vascular oxidative damage in AMD. It is possible that longer treatment and/or careful titration of dose would result in ocular vessel damage, and potentially in damage to other cell types. While photoreceptors and healthy RPE cells are postmitotic, endothelial cells retain proliferative capacity, and can proliferate in response to vascular injury or angiogenic stimuli (81-82). Such compensatory expansion could partially mask or delay the appearance of phenotypes induced by oxidative stress. Alternatively, cell-type-specific differences in the induction of antioxidant defenses may contribute to differences in sensitivity to oxidative damage and the rate of degeneration. Thus, without much longer treatment periods, it is difficult to conclude that vascular oxidative damage cannot initiate AMD-like phenotypes. Additionally, although DAAO-BV mice did not show detectable degeneration, more subtle alterations in the RPE or photoreceptors may still be present and warrant further investigation.

Targeting expression to rod photoreceptors led to an interesting finding of RPE degeneration specifically in the central area, with sparing of the periphery. As the macula is in the central retina, this result might be consistent with a greater vulnerability of the central retina, even in animals without a macula. Surprisingly, this RPE degeneration was not accompanied by rod degeneration, suggesting that rods themselves did not undergo autonomous degeneration. Visual function remained intact, likely because the damage was localized to the center of the eye and there was no rod loss. However, at higher D-alanine concentrations (0.75M), both RPE and rod degeneration were observed. These findings indicate that RPE cells are more susceptible to oxidative stress than rod photoreceptors *in vivo* agreeing with ATAC-seq findings in patients with AMD (83). We speculate that, as rods normally shed outer segment material which is taken up and digested by RPE cells, rods may not be as affected by oxidation of their outer segments. RPE cells, tasked with digestion of this material, may be unable to process oxidized material efficiently, to their own detriment. Interestingly, we observed that severe RPE degeneration in DAAO-RPE animals initiated in the central region, despite roughly equal DAAO protein levels across the eye (Fig. S1). This could be due to a non-uniform distribution of D-alanine, in addition to, or instead of, more susceptibility to oxidative damage in the central RPE/retina.

Although the DAAO-RPE model recapitulated many key features of dry AMD, we did not observe the accumulation of drusen-like deposits, which are a hallmark of AMD. The functional role of drusen remains debated, i.e. whether they are merely markers of underlying pathology or active drivers of disease progression. Studies showing that laser removal of drusen does not improve clinical outcomes highlight this uncertainty (84). One reason why we did not observe deposits is the relatively short, 90 day treatment duration. More time may be required for oxidized lipids and proteins to accumulate into detectable deposits or for dysregulation of lipid-handling pathways to manifest. Future studies using longer treatment durations, treatment of aged animals, and/or different D-alanine concentrations may help address this limitation.

One benefit of a model is that it can allow evaluation of potential therapeutics. An AAV vector, AAV8/BEST1-NRF2, that expresses NRF2 only in the RPE, was previously found to protect the RPE, photoreceptors, choriocapillaris, and deep retinal vessels, in an acute oxidative model, the sodium iodate model (40, 85). It also preserved vision in this model, as well as in 3 strains of mice with RP (19). In the DAAO-RPE model, we found that it protected the RPE cells, highlighting the potential of this model for therapeutic discovery.

AMD is a complex disease with several factors contributing to disease onset and progression including age, high fat diet, and complement activation. It would be interesting to pair DAAO-mediated oxidative damage with other risk factors to determine whether new phenotypes would arise, or occur more rapidly. Another future direction of interest is to determine whether there is a window of time where the damage can be repaired, which can be tested by simply removing D-alanine from the drinking water. To extend the utility of the model, another approach is to use viral delivery of the DAAO construct, which is underway in our lab. This could expand its use to more relevant species, such as non-human primates, which have a macula. Furthermore, the method could be expanded by creating engineered versions of HyPer-DAAO constructs, with higher or lower efficiency, or subcellular targeting. Finally, while our work has focused on retinal cell types relevant to dry AMD, oxidative damage is implicated in many other diseases, such as glaucoma (86-87). Extending this model to cell types relevant to other ocular or non-ocular disorders could broaden its impact beyond AMD.

## Materials and Methods

### Mice

CD-1 (Strain #: 022) mice were purchased from Charles River Laboratories. C57BL6J (Strain #: 000664), Tie2-cre (Strain #:008863), Rho-icre (Strain #:015850), and RPE65creERT2 (Strain #:035973) mice were purchased from The Jackson Laboratory. DAAO-LoxP mice were developed in the C57/Bl6 background and have been previously characterized (39). All mice were bred and maintained at Harvard Medical School on a 12-hour alternating light and dark cycle. Animals were fed 5053 mouse chow (LabDiet). All experimental procedures were approved by the Institutional Animal Care and Use Committee (IACUC) at Harvard University. Primers used for genotyping are in the oligonucleotides list (SI Appendix, Table S1), but Rho-icre was genotyped using Transnetyx with their validated probes for Rho-icre. DAAO-cre animals used in these experiments were double heterozygotes and were confirmed to be rd8 negative. The n, or number of animals used in each experimental group, is labeled in the figure legends.

### Alanine treatment and tamoxifen injections

D-alanine treatment was initiated in adult mice (6-12 weeks old). Alanine solutions were made using mouse drinking water from the animal facility. D-alanine (Oakwood Chemical) or L-alanine (Oakwood Chemical) was dissolved at a 10X (for 0.0625M final concentration) or 5X (for 0.1M final concentration) or 1X (for 0.75M final concentration) concentration. Solutions were filtered with 0.45µm vacuum filter units (Corning) and stored at 4 degrees Celsius for up to 2 weeks. Alanine water was diluted from the 10X or 5X stock and poured in a clean water bottle. The alanine water was provided ad libitum continuously without any breaks during the indicated treatment period and the water was changed every week. DAAO-RPE65creERT2 mice were treated with tamoxifen via intraperitoneal injections. Mice were injected with 100 uL of 20 mg/mL tamoxifen (MilliporeSigma ) dissolved in corn oil (MilliporeSigma) for 5 consecutive days approximately 2 weeks (1-3 weeks) before alanine treatment. A 25G needle with a 1 mL syringe was used for injections and tamoxifen was dissolved in corn oil via sonication in an ultrasonic bath (Branson Ultrasonics) for 1-2 hours and stored at 4 degrees Celsius for up to 1 week.

### Optomotor response

The optomotor response was assayed by the Optodrum (Striatech) as previously described (88). In a dark room, mice were placed on the Optodrum platform for mice. The black and white stripes were displayed at 99.7% contrast with a rotation speed of 12 degrees/s randomly alternating between clockwise and counterclockwise directions to average both eyes and obtain general visual acuity. The Optodrum software automatically detected head movements, and the software was manually paused if the Optodrum lost track of the head of the mouse or when mice were grooming, to avoid tracking inaccurate head movements. The recording was immediately resumed when the Optodrum reidentified the head or when the mouse stopped grooming.

### OCT and FFA

Animals were anesthetized with ketamine and xylazine mix (80 mg/kg ketamine, 10 mg/kg xylazine diluted in 1X PBS). Pupils were dilated with Tropicamide 1% (Bausch + Lomb) solution, and Vista Gonio Eye Lubricant (Hypromellose Ophthalmic Solution) was used to keep the eye moist during imaging. The optic nerve head was used as a landmark to center the eye. OCT, fundus, and FFA images were taken with Phoenix Micron IV retinal microscope (Pheonix-Micron). FFA was performed as previously described (85). After imaging, Terramycin (Zoetis) was added to the cornea to prevent infection and to keep eyes moist until animals recovered from the anesthesia. ONL thickness was measured in ImageJ using OCT images from the center of the eye using the optic nerve as a reference point. Three measurements were made per image and 6 measurements (3 measurements x 2 eyes) were averaged for the ONL thickness measurement (Fig. S31).

### ERG

Scotopic, flicker and photopic ERGs were collected using an Espion E3 System (Diagnosys LLC) as previously described (89-90). Mice were dark-adapted for at least 2 hours prior to the start of the experiment. Anesthesia was induced by IP injection of a ketamine/xylazine cocktail (80/10 mg/kg) diluted in sterile PBS. Each pupil was dilated by adding one drop of Tropicamide 1% (Bausch + Lomb) solution to the eye. To keep eyes moist during ERG acquisition, 10µl of PBS were added to each eye after the active electrodes were carefully placed on the cornea. Scotopic ERG was performed first, at an intensity of 0.1cd.s/m2. This was directly followed by flicker ERG at an intensity of 3cd.s/m2 and flash frequencies of 0.5, 10, 20, 30, 40 and 50Hz. The animals were then light adapted for six minutes before photopic testing. This consisted of white flashes applied to elicit ERG responses at multiple, increasingly bright intensities of 1, 10, 100, and 1000cd.s/m2 with a 30cd.s/m2 white light background. Both eyes were measured at the same time for all tests. After ERG acquisition, Terramycin (Zoetis) antibiotic ophthalmic ointment was applied to each eye to prevent infection and keep eyes moist until each animal fully recovered from anesthesia.

### Tissue processing and histology

Mice were euthanized with carbon dioxide and cervical dislocation. Eyes were enucleated using Dupont #55 forceps and placed in a dissection dish containing 1X PBS for dissection. For flatmounting the RPE, eyes were cleaned of muscle tissue using 2.5mm Vannas scissors. A 25G needle was used to puncture the cornea, and the cornea, iris and optic nerve were removed. The retina was gently detached from the RPE and the sample was fixed in 4% paraformaldehyde for 2 hours at room temperature or 4 degrees Celsius overnight. For RPE flatmounting, samples were washed 3 times for 5 minutes with 1X PBS and then blocked in Donkey Block for 15 minutes. RPE samples were incubated in primary antibody cocktail diluted in Donkey Block for 2 hours at room temperature or overnight at 4 degrees Celsius. Antibody catalog numbers and dilution factors can be found in the antibody list (Table S2) and phalloidin was introduced into the primary antibody cocktail. RPE samples were washed 3 times with 1X PBS and then incubated in secondary antibody cocktail (1:750 antibody in Donkey Block) for 1 hour at room temperature. RPE samples were washed 3 times with 1X PBS and then two radial incisions were made using 4 mm Vannas spring scissors. Additional radial incisions were made using a disposable safety scalpel (FST 10000-10) with the RPE side facing the coverslip and the flattened RPE was mounted in Fluoromount-G mounting medium for imaging. Tissue sections were embedded in OCT:30% sucrose and sectioned on a cryostat for staining with primary and secondary antibodies (SI Appendix, SI Methods). HCR (hybridization chain reaction) was performed on retinal flatmounts to visualize cones as previously described (88, 91; SI Methods). Images were taken with Olympus VS200 Slide Scanner or Yokogawa Spinning disk confocal microscope (SI Methods). RPE quantification was performed using Cellpose-SAM image segmentation and ImageJ (93; SI Methods). Cone quantification from retinal flatmounts was carried out using an adaptation of a Fiji macro that was previously described (40, 94-95; SI Methods).

### TEM

Experimental mice were anesthetized with an IP injection of a ketamine-xylazine (100 mg/kg and 10 mg/kg, respectively) cocktail and were placed on a perfusion stage. Transcardial perfusion with 4% paraformaldehyde in HBSS was performed, and both eyes were immediately enucleated. The remaining muscles and the optical nerve were cut away. Then, using a needle, a hole was made in the cornea close to the limbus, and a larger cut was made using surgical scissors to allow the fixative to go inside the eye. It’s crucial to complete this step within a few minutes after the eye is enucleated. The sample was subsequently prefixed in 1.25% formaldehyde, 2.5 % glutaraldehyde for 20-30 min. Next, the cornea was fully removed by cutting along the limbus. Then, the lens was carefully removed with the needle.

The sample was subsequently fixed in a mixture of 1.25% formaldehyde, 2.5 % glutaraldehyde in 0.1 M sodium cacodylate buffer, pH 7.4 for 3-4 hrs. After that, the samples were washed 3 times in 0.1M cacodylate buffer (pH 7.2) and briefly washed in distilled water. The remaining eyecups were postfixed with 1% osmium tetroxide/1.5% potassium ferrocyanide in 0.1M cacodylate buffer for 12 hours (overnight) at room temperature in the dark. Following this, the samples were stained with aqueous 5% uranyl acetate or 2 hrs, next washed 3 times in 0.1M cacodylate buffer (pH 7.2) and were then briefly washed in distilled water. Next, the samples were dehydrated in an ascending series of ethanol concentrations, equilibrated in propylene oxide, and infiltrated and embedded in epoxy resin (Araldite 502/Embed-812 embedding media). Finally, the eyecups were positioned in molds and polymerized in the oven at 60°C for 48 hours.

### SEM

The RPE and retina were carefully separated from freshly enucleated eyes and fixed in 2.5% glutaraldehyde prepared in 0.1 M cacodylate buffer (pH 7.2) for 1-2 hours at room temperature. Following fixation, tissues were rinsed several times in 0.1 M cacodylate buffer (pH 7.2) and subsequently in distilled water. Samples were dehydrated through a graded ethanol series and subjected to critical-point drying using liquid CO_2_ (Tousimis Autosamdri 815). The dried specimens were mounted on aluminum stubs with carbon adhesive tabs, coated with a 5 nm layer of platinum using a Leica EM ACE600 sputter coater, and imaged with a Hitachi S-4700 field-emission scanning electron microscope.

### Bulk RNA-seq

RNA was extracted from RPE cells as previously described using a protocol adapted from Wang et al., 2012 (20, 92). In brief, the posterior eye cup was dissected by removing extraneous muscle tissue, cornea, iris, lens and retina in 1X PBS. The posterior eye cup was then incubated in RNAprotect Cell Reagent (Qiagen) for 10 minutes at room temperature to simultaneously detach the RPE from the Bruch’s membrane and protect the RNA. The tube was then inverted 10 times to facilitate the detachment of the RPE cells and the posterior eyecup was removed. The detached RPE cells were centrifuged at 2,500 rpm (685xg) for 5 minutes. The RPE cell pellet was resuspended in lysis buffer RLT from the RNeasy Micro kit (Qiagen) and homogenized with a disposable pestle grinder (Fisher) using a motor mixer (Cole-Parmer) for 45 seconds. Then, the RNeasy Micro kit was used per manufacturer’s protocol. Extracted RNA samples were sent to Plasmidsaurus for processing and analysis. RNA-seq was performed by Plasmidsaurus using Illumina Sequencing Technology with custom analysis and annotation (3′ end counting, Illumina NovaSeq X Plus).

### Statistical tests

All group data are shown as mean ± SD unless otherwise noted. All statistical tests were performed using GraphPad Prism Version 10. The normalcy of the data was assessed by Shapiro-Wilk test. If the data fit a normal distribution, a parametric two-tailed Student’s t test, multiple t-test, or ANOVA was used. If the data did not fit a normal distribution, a nonparametric test was used instead. Differences between groups were determined to be statistically significant when the p-value was less than 0.05.

### Subretinal injections

AAVs were produced in HEK293T cells and isolated with an iodixanol gradient as previously described (96; SI Methods). Neonatal mice were injected in the subretinal space at postnatal day 0 or 1 as previously described (88). In brief, neonates were anesthetized on ice and buprenorphine (0.05-0.1mg/kg) was injected subcutaneously. A 30-gauge needle was used to open the palpebral fissure, and injections were performed using a FemtoJet Microinjector (Eppendorf) and glass needle made by pulling a Wiretrol II capillary with a needle puller (Sutter Instruments, Model P-97) and beveling with a microgrinder (Narishige). AAV8/BEST11-NRF2 and AAV8/BEST11-6x-Stop (40) were delivered at a dose of approximately 5E8 genome copies/eye (gc/eye) and a tracer virus, AAV8/hRedOpsin-mCherry (92), Addgene Plasmid #164426), was delivered at 5E7 gc/eye. FastGreen was added to the AAV at a final concentration of 0.25%. Approximately 0.2uL of AAV was injected in the subretinal space and a drop of proparacaine (Akorn) was administered to the eye post-injection.

## Acknowledgments

We would like to thank Dr. Sophia Zhao for generating the AAV8/BEST1-NRF2 virus and Dr. Sean Wang for generating the AAV8/hRedOpsin-mCherry virus. DAAO-LoxP mice were created by Novartis and were provided by Dr. Thomas Michel. The images were acquired using Microscopy Resources on the North Quad (MicRoN) core at Harvard Medical School. The electron microscopy images were taken on the Hitachi S-4700 scanning electron microscope and JEOL JEM-120i transmission electron microscope at the Harvard Medical School Electron Microscopy Facility. These studies were supported by funds from HHMI (to C.L.C.), the Fujifilm Fellowship (K.E.S.), Foundation Fighting Blindness (M.V.I.), and National Institutes of Health grants R01NS131182 and R33HL157918 (to T.M.).

