## Supplementary material for "A Chemogenetic Model of Oxidative Damage for Ocular Disease": SI_Appendix

*Constance L. Cepko
**Email:** cepko@genetics.med.harvard.edu


**This PDF file includes:**

Figures S1 to S34
Tables S1 to S2

### SI Methods

#### Dissections for flatmounting

Mice were euthanized with carbon dioxide and cervical dislocation. Eyes were enucleated using Dupont #55 forceps and placed in a dissection dish containing 1X Phosphate-Buffered Saline (PBS) for dissection. For flatmounting the RPE, eyes were cleaned of muscle tissue using 2.5mm Vannas scissors. A 25G needle was used to puncture the cornea, and the cornea, iris and optic nerve were removed. The retina was gently detached from the RPE using Dupont #55 forceps and the RPE (still attached to the choroid and sclera) was fixed in 4% paraformaldehyde for 2 hours at room temperature or 4 degrees Celsius overnight. For flatmounting the retina, the retina which was still attached to the lens was incubated in 4% paraformaldehyde for 30 minutes.

#### Histology for retinal flatmounts

HCR (Hybridization chain reaction) V3 probes against Arr3 were ordered from Molecular Instruments and HCR for flatmounts was performed as previously described (1). Paraformaldehyde fixed eyes were placed in 96 well plates and permeabilized in 70% ethanol for 2-4 hours. Retinas were incubated in preheated HCR wash buffer (Molecular Instruments) for 5 min at room temperature and then HCR hybridization buffer (Molecular Instruments) for 30 min at 37 degrees Celsius. Probe solution was made by diluting 3 uL of Arr3 probes in 500 uL of preheated hybridization buffer and incubating the solution at 37 degrees Celsius for 30 min. Samples were incubated in probe solution overnight at 37 degrees Celsius. Samples were washed twice with preheated HCR wash buffer for 30 minutes each at room temperature. Samples were then washed twice with 5X SSCT (5X SSCT, 0.1% Tween-20 in 1X PBS) for 20 minutes each at room temperature. The two HCR amplifier hairpins (Molecular Instruments) were snapcooled separately by heating to 95 degrees Celsius for 90 seconds and then cooling for 30 minutes at room temperature in the dark. 4 uL of each cooled hairpin were added to 500 uL of prewarmed HCR amplification buffer (Molecular Instruments) and incubated at room temperature for 5 minutes in the dark. Samples were preincubated in probe amplification buffer for 10 minutes at room temperature and then in the amplifier solution overnight at room temperature in the dark. Samples were washed twice for 20 minutes with 5X SSCT at room temperature in the dark. Samples were stored in 1X PBS at 4 degrees Celsius until flatmounting. After removing the lens and introducing 4 radial incisions into the retina, the retinas were mounted in Fluoromount-G mounting medium for imaging.

#### Dissections for sectioning

Mice were euthanized with carbon dioxide and cervical dislocation. Eyes were enucleated using Dupont #55 forceps and placed in a dissection dish containing 1X PBS for dissection. The eyes were cleaned of muscle tissue using 2.5mm Vannas scissors. A 25G needle was used to puncture the cornea. The eyes were then fixed in 4% paraformaldehyde for 5 min and then dissected in 4% paraformaldehyde to carefully remove the cornea, iris and lens, and shorten the optic nerve without detaching the retina from the RPE. The remaining eye cup was fixed overnight in 4% paraformaldehyde at 4 degrees Celsius.

#### Embedding and Sectioning

The fixed eye cups were washed 3 times in 1X PBS for 5 minutes. The eyes were then preincubated in 7% sucrose in 1X PBS for 5-10 minutes and then incubated in 30% sucrose in 1X PBS for 1 hour or until the eye sank to the bottom of the sucrose solution. Then, the eye was transferred to a 1:1 OCT:30% sucrose solution in a cryomold and placed in a dry ice ethanol bath until frozen. Samples were kept at -80 degrees Celsius until sectioning. Frozen samples were subsequently sectioned at 18µm thick sections and mounted onto Superfrost plus slides. Slides were stored at -80 degrees Celsius until used.

#### Histology for frozen sections

Frozen sections were stored at -80 degrees Celsius until used. Sections were thawed at room temperature for 5 minutes. Slides were washed with 1X PBS twice and then dried completely. Slides were then blocked in Donkey Block for 15 minutes. Slides were then incubated in primary antibody cocktail diluted in Donkey Block for 2 hours at room temperature or overnight at 4 degrees Celsius. Slides were washed 3 times with PBS and then incubated in secondary antibody cocktail (antibodies diluted 1:750 in Donkey Block) for 1 hour at room temperature. After 1 wash with 1X PBS for 5 minutes, slides were incubated in DAPI (1ug/mL in 1X PBS) for 5 minutes at room temperature and then washed again with 1X PBS for 5 minutes. After slides were dried completely, Fluoromount-G mounting media was added to the slides and the slides were coverslipped for imaging.

For C3 staining, cryosections were washed in PBST to remove OCT and equilibrated in TN buffer (0.1 M Tris-HCl, pH 7.5, 0.15 M NaCl). Antigen retrieval was performed in 10 mM citrate buffer (pH 6.0) using a 65 °C water bath for 10 min, after which sections were allowed to cool to room temperature and were washed in TN buffer and PBS. For flat-mount preparations, tissue was bleached in 5% $H_2O_2$ for 3 h at 37 °C, followed by incubation in 10 mM citrate buffer (pH 6.0) at 37 °C for 1 h. Sections and flat mounts were blocked in 5% donkey serum and 0.3% BSA, then incubated with anti-C3 antibody (Abcam, ab97462; 1:100) overnight at 4 °C. The primary antibody was detected with a donkey anti-rabbit secondary antibody (1:750) for 2 h.

#### Imaging

All flatmount images were acquired on Olympus VS200 Slide Scanner with a UPlan X Apo 10x/0.4 Air objective and Hamamatsu Orca fusion BTsCMOS monochrome camera. All sections were imaged with Yokogawa Spinning disk confocal microscope with 50 µm pinhole disk and 405, 488, 561, and 640 laser lines. The objectives used were either Plan Apo λ 20x/0.8 air, Plan Fluor 40x/1.3 oil, or Plan Apo λD 60x/1.42 oil objectives, and the Andor Zyla 4.2 Plus sCMOS monochrome camera was used. All flatmount images were analyzed on ImageJ/Fiji (NIH). ImageJ/Fiji or OMERO (Open Microscopy Environment) were used to view fluorescent sections.

#### Bulk RNA-seq Analysis

Quality of the fastq files was assessed using FastQC v0.12.1. Reads were then quality filtered using fastp v0.24.0 with poly-X tail trimming, 3' quality-based tail trimming, a minimum Phred quality score of 15, and a minimum length requirement of 50 bp. Quality-filtered reads were aligned to the reference genome using STAR aligner v2.7.11 with non-canonical splice junction removal and output of unmapped reads, followed by coordinate sorting using samtools v1.22.1. PCR and optical duplicates were removed using UMI-based deduplication with UMIcollapse v1.1.0. Alignment quality metrics, strand specificity, and read distribution across genomic features were assessed using RSeQC v5.0.4 and Qualimap v2.3, with results aggregated into a comprehensive quality control report using MultiQC v1.32. Gene-level expression quantification was performed using featureCounts (subread package v2.1.1) with strand-specific counting, multi-mapping read fractional assignment, exons and three prime UTR as the feature identifiers, and grouped by gene_id. Final gene counts were annotated with gene biotype and other metadata extracted from the reference GTF file. Sample-sample correlations for sample-sample heatmap and PCA were calculated on normalized counts (TMM, trimmed mean of M-values) using Pearson correlation. Differential expression was done with edgeR v4.0.16 using standard practice including filtering for low-expressed genes with edgeR::filterByExprwith default values. Functional enrichment, when available, is performed using gene set enrichment analysis with gseapy v0.12 using the MSigDB Hallmark gene set.

#### Sulfo-NHS-Biotin Treatment

Sulfo-NHS-Biotin Treatment was performed as previously reported by Wang et al., 2019 (2). Animals were IP injected with 300 uL of 20 mg/mL EZ-Link™ Sulfo-NHS-Biotin (Thermo Scientific) in 1X PBS. After waiting at least 10 minutes post IP injection, the mice were perfused with 25 mL of 1X PBS and then perfusion fixed with 25 mL of 1% paraformaldehyde diluted in 1X PBS. Eyes were post fixed in 1% paraformaldehyde for 1 hour and then dissected as described above.

#### Cell ROX staining

Animals were euthanized by carbon dioxide treatment followed by cervical dislocation. Eyes were enucleated using Dupont #55 forceps and placed in a dissection dish containing 1X PBS for dissection. Eyes were cleaned of muscle tissue using 2.5mm Vannas scissors. A 25G needle was used to puncture the cornea, and the cornea, iris and optic nerve were removed. The retina was gently detached from the RPE and the tissues were incubated in retinal culture media (1:1 mixture of DMEM and F-12, 8mM L-glutamine, 1X B27, 1X N2, and 100 U/mL penicillin-streptomycin) with 5mM CellROX (Thermo Fisher Scientific) for 30 minutes at 37 degrees Celsius and 5% CO2. Tissue was washed 3 times with 5 minute washes in 1X PBS. Eye cups were then fixed in 3.7% paraformaldehyde for 15 minutes. Samples were washed for 5 minutes in 1X PBS, stained with Hoescht dye (1.23 ug/mL in 1X PBS) for 5 minutes at room temperature. Then, samples were washed for 5 minutes in 1X PBS. RPE samples were mounted in Fluoromount-G mounting media for imaging as previously described above. Retinas were placed in SecureSeal™ Hybridization Chambers (Grace Biolabs) and imaged in PBS without drying.

#### Cone quantification

Cone quantification from CAR HCR stained retinal flatmounts was carried out using an adaptation of a Fiji macro that was previously described (3-5). Four lines were drawn from the outer edge of each leaflet in the retinal flatmount to the optic nerve head in the center. The Fiji macro was used to draw and save 250 x 250 µm2 square ROIs in the periphery (1/4 distance of the line from the outer edge of the flatmount), midperiphery (1/2 distance), and center (3/4 distance) as tiffs (SI Appendix, Fig. S32). Images that looked out of focus or looked to have physical damage were removed from analysis. The Fiji macro then automatically processed the ROI images and applied a threshold to quantify the number of CAR-positive cones in the image. All of the counts from the center, midperiphery, and periphery of the image were averaged by position.

#### RPE quantification

ImageJ was used to create 250 x 250 $µm^2$ ROIs in RPE flatmount images in the center, mid-periphery and far periphery. In brief, a circular ROI was drawn around the RPE flatmount marking the boundaries of the flatmount. Then, 5 lines were drawn from the outer boundary of the RPE flatmount to the optic nerve head. An ImageJ macro was used to create and save 250 x 250 $µm^2$ square ROIs at 1/4 distance on the line (periphery), 1/2 distance (mid-periphery), and 3/4 distance (center) for each line drawn creating 5 ROIs per RPE flatmount. Cellpose-SAM, an AI segmentation algorithm, was used to segment the RPE in the 250 x 250 $µm^2$ images (SI Appendix, Fig. S33 and S34). Images that looked out of focus were removed from analysis. Segmented RPE cells were analyzed in ImageJ to measure total RPE count, hexagonal shape factor ratio (HSFR), and eccentricity.

#### AAV Production

AAV8BEST1-NRF2 plasmid was generated as previously described (6-7) and AAVs were produced as previously described (8). In brief, HEK293T cells were seeded onto five 15 cm dishes and grown in 10% FBS/DMEM/PS media (Thermo Fisher Scientific). Cells were transfected at 100% confluency with pAAV-Rep2/Cap8 (Rep/Cap packaging plasmid), pAAV-Helper (adenovirus helper plasmid), and the AAV vector plasmid of interest (transfer plasmid) with polyethylenimine (PolyScience). Cells were incubated in 10% NuSerum/DMEM/PS (BD Biosciences) for 24 hours and then DMEM/PS (without serum) for 48 hours. AAVs in the supernatant were collected 72 hours after transfection, and viruses were precipitated with polyethylene glycol (Sigma) overnight. Precipitated AAVs were collected by centrifugation, and centrifuged in an iodixanol gradient to remove cellular debris. The AAV preparations were washed 3 times with PBS and concentrated using a centrifugal filter unit with 100KDa molecular weight cut off (MilliporeSigma). The concentration of the AAVs were semi-quantitatively assessed by running an SDS-PAGE gel and staining with SYPRO Ruby (Molecular Probes). VP1, VP2 and VP3 bands were compared to a reference vector. AAV preparations were aliquoted and stored at -80 degrees Celsius for long term storage and at 4 degrees Celsius for short term storage of up to 1 week.

### SI Figures

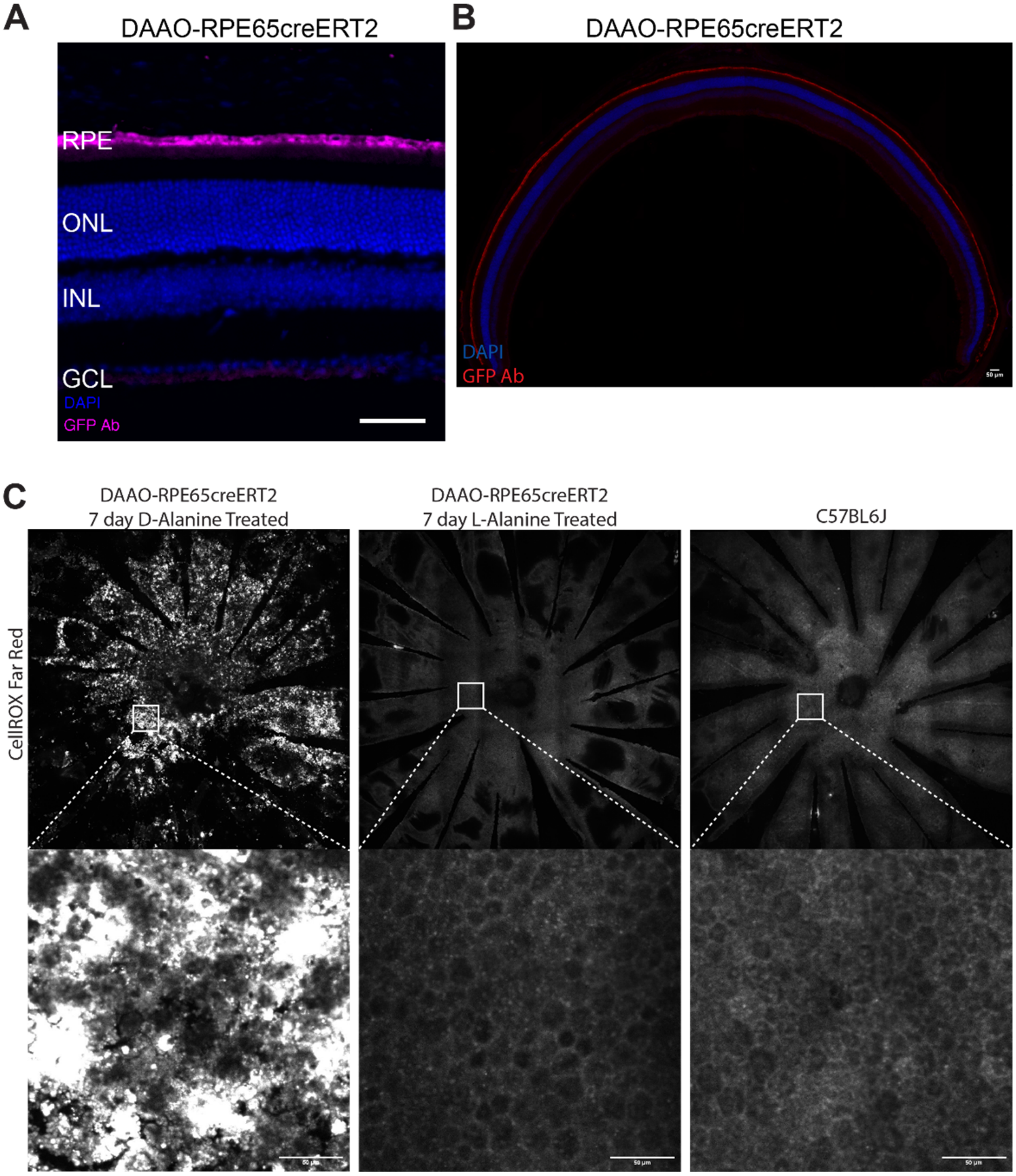


**Fig. S1: Examination of DAAO expression in the DAAO-RPE model** (A) DAAO-RPE mice were injected with tamoxifen for 5 consecutive days and 14 days later treated with 0.0625M L-alanine for 60 days. Frozen sections were stained with anti-GFP and DAPI to determine the expression pattern of HyPer-DAAO (Scale Bar = 50 µm). (B) DAAO-RPE mice were injected with tamoxifen for 5 consecutive days and 14 days later treated with 0.0625M L-alanine for 30 days. Frozen sections were stained with anti-GFP and DAPI to determine the expression pattern of HyPer-DAAO (Scale Bar = 50 µm). (C) CellROX, a fluorogenic dye for oxidative damage detection, was used to stain RPE flatmounts from DAAO-RPE animals that had been injected with tamoxifen for 5 consecutive days, ~2 weeks before alanine treatment. Animals were then treated with 0.0625M D-alanine or L-alanine for 7 days and CellROX staining was performed. An age matched C57BL6J control was also included (Scale Bar = 50 µm).

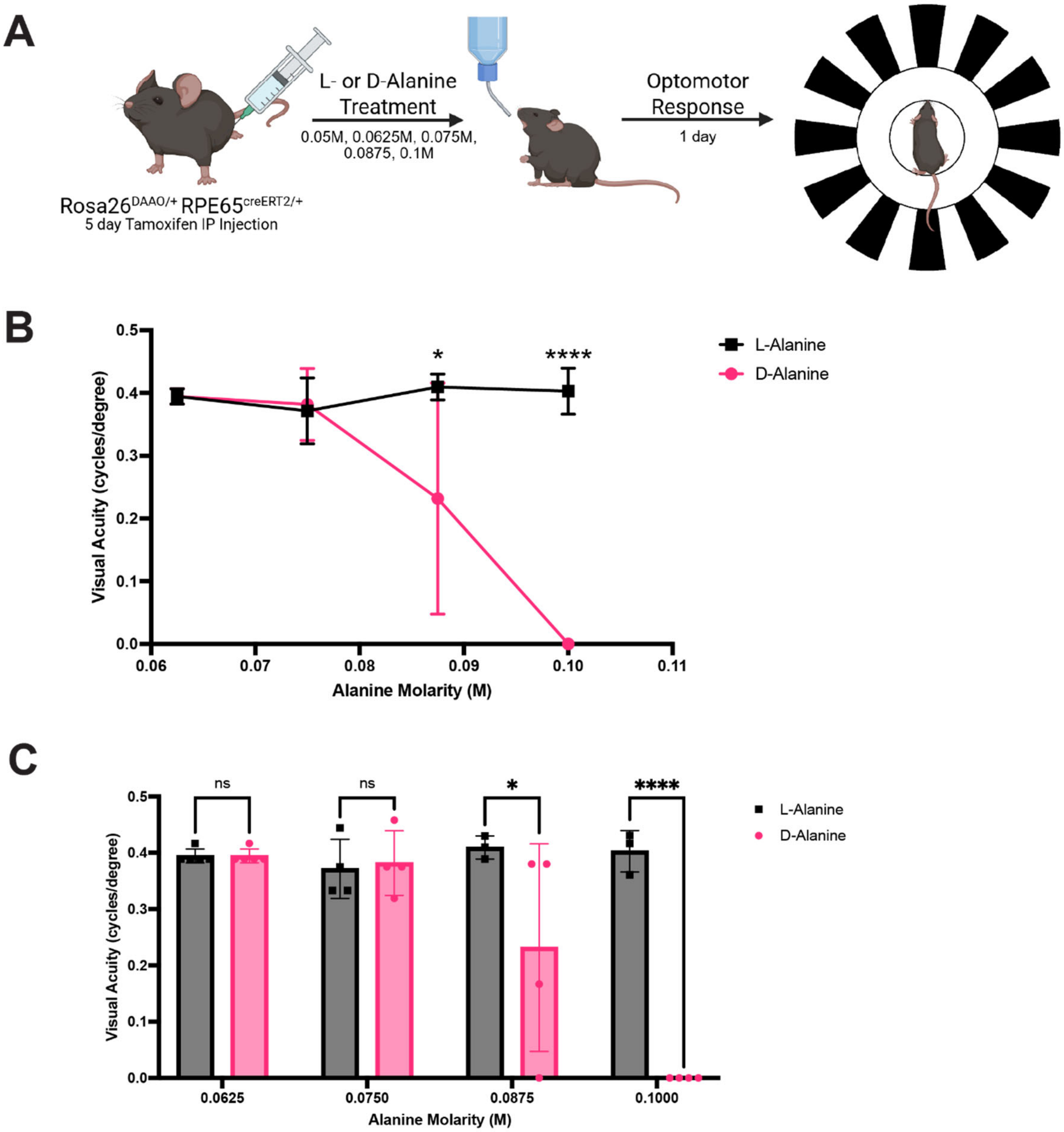



**Fig. S2: Titration of D-alanine to assess visual acuity in the optomotor assay** (A) Experimental schematic of titration experiment including concentrations of alanine used. DAAO-RPE animals were IP injected with tamoxifen for 5 consecutive days and then ~2 weeks later treated with alanine for 1 day. (B-C) Titration experiment with a narrower alanine concentration range and higher n. Data displayed in 2 different ways. (B) XY plot of titration experiment with narrower range. Data displayed as mean ± SD. Two-way ANOVA, (0.0625M L-Alanine: $n = 5$, 0.0625M D-Alanine: $n = 5$, 0.075M L-Alanine: $n = 4$, 0.075M D-Alanine: $n = 4$, 0.0875M L-Alanine: $n = 3$, 0.0875M D-Alanine: $n = 4$, 0.1M L-Alanine: $n = 3$, 0.1M D-Alanine: $n = 4$). (C) Grouped bar graph of titration experiment shown in B. Data displayed as mean ± SD. Two-way ANOVA, (0.0625M L-Alanine: $n = 5$, 0.0625M D-Alanine: $n = 5$, 0.075M L-Alanine: $n = 4$, 0.075M D-Alanine: $n = 4$, 0.0875M L-Alanine: $n = 3$, 0.0875M D-Alanine: $n = 4$, 0.1M L-Alanine: $n = 3$, 0.1M D-Alanine: $n = 4$). ns = not significant, *$p < 0.05$, **$p < 0.01$, ***$p < 0.001$, ****$p < 0.0001$.

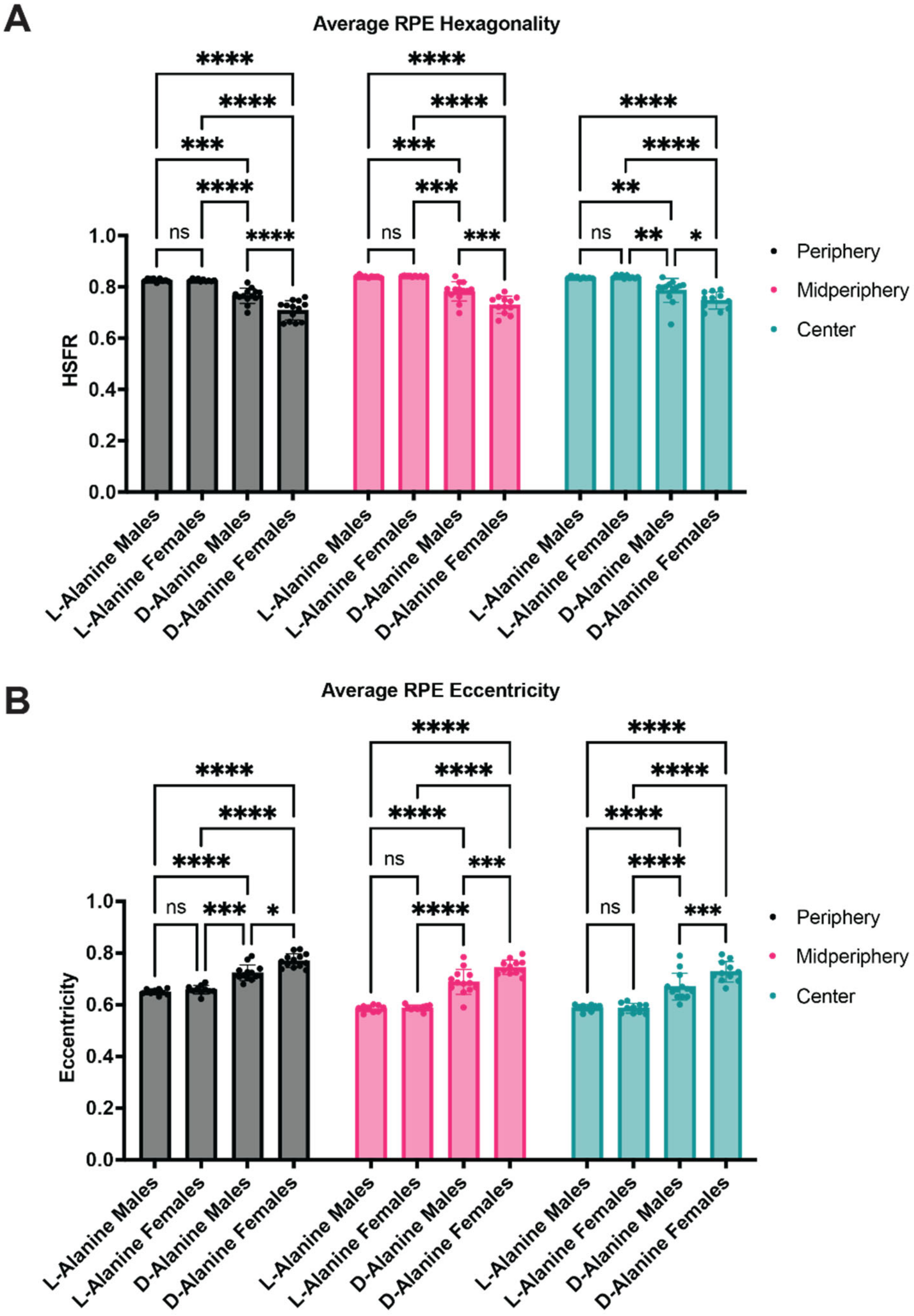


**Fig. S3: Quantification of RPE hexagonality and eccentricity in DAAO-RPE mice** DAAO-RPE animals were treated with D- or L-alanine for 90 days and phalloidin stained RPE flatmounts were imaged and quantified (A) hexagonality and (B) eccentricity were evaluated using ImageJ. Data are displayed as mean ± SD. Two-way ANOVA, (D-Alanine Males: n = 13, D-alanine Females: n = 11-13, L-Alanine Males: n = 9, L-Alanine Females: n = 10), ns = not significant, $*p < 0.05$, $**p < 0.01$, $***p < 0.001$, $****p < 0.0001$.

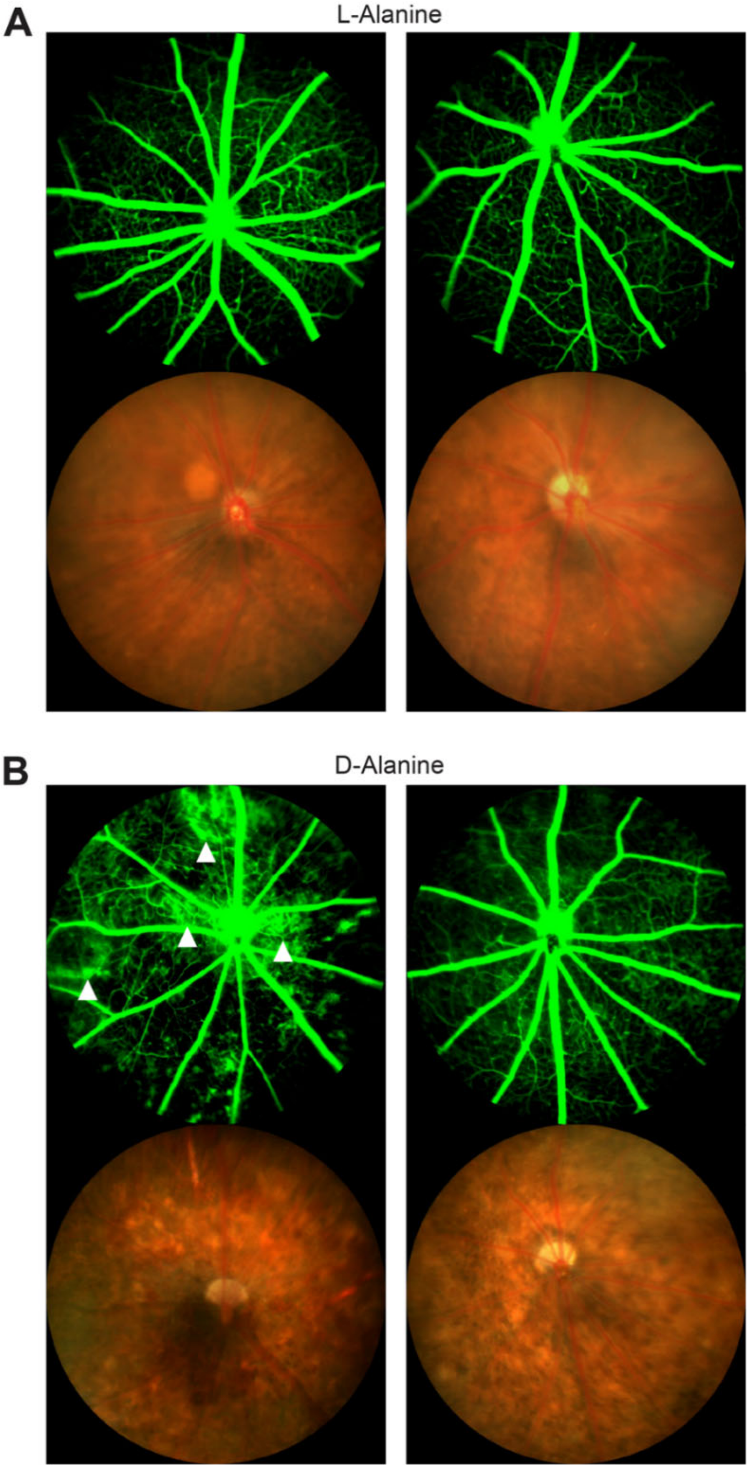


**Fig. S4: Examination of fluorescein distribution in D-alanine and L-alanine treated DAAO-RPE mice.** Live images of DAAO-RPE mice treated with 0.0625M D- or L-alanine for 79 days and injected with fluorescein dye for live detection of tracer using FFA imaging. (A) L-alanine treated (B) D-alanine treated. Arrowheads indicate regions with fluorescein.

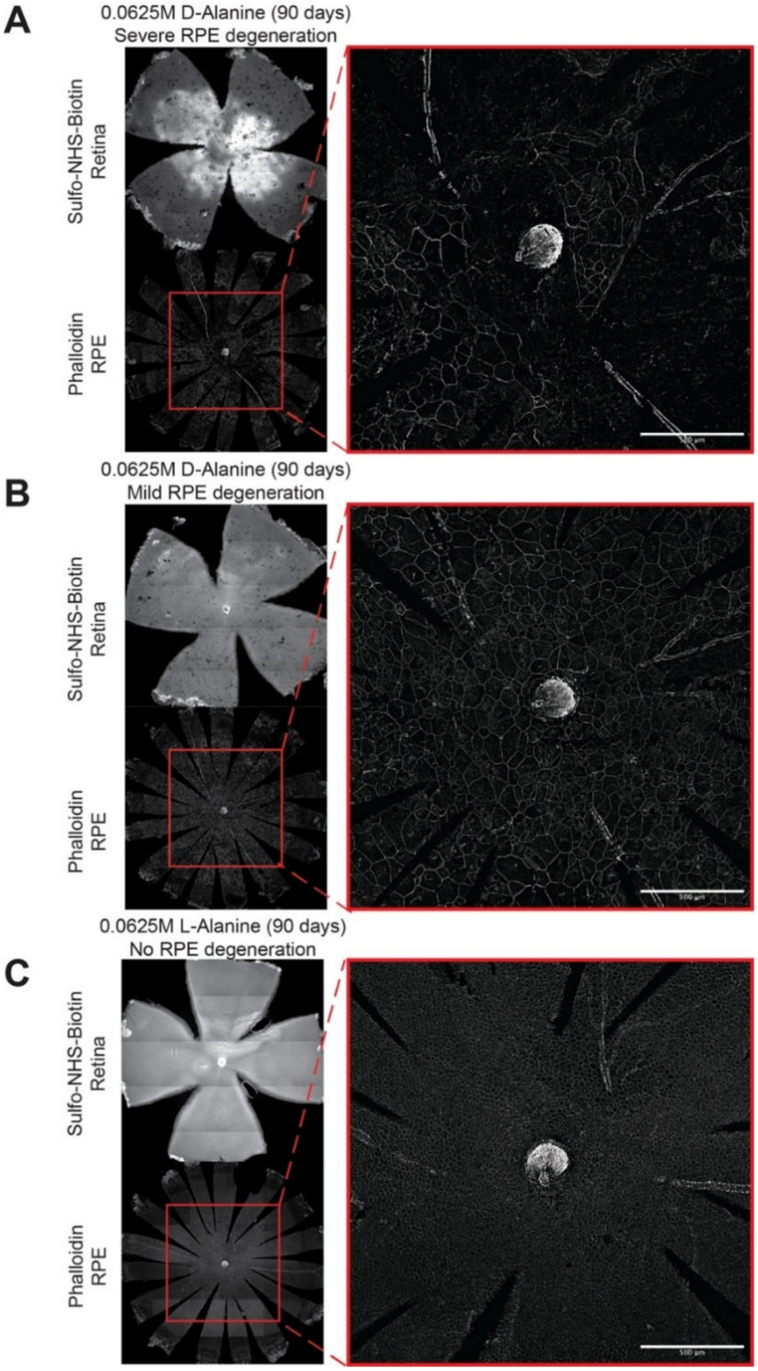



**Fig. S5: Examination of sulfo-NHS-biotin distribution in D-alanine treated DAAO-RPE mice.** Retinal flatmounts of sulfo-NHS-biotin injected DAAO-RPE mice which were treated with 0.0625M D- or L-alanine for 90 days. Flatmounts were stained with Streptavidin-TexasRed to visualize biotin as an indicator of vascular permeability and/or breakdown of the blood-retinal barrier. (A) D-alanine treatment with significant RPE degeneration. Streptavidin stained retina (Top) is shown along with the phalloidin stained RPE flatmount from the same eye (Bottom). Bright white staining in the central area indicates area of streptavidin staining. (B) D-alanine treatment with mild/moderate RPE degeneration (C) L-alanine treated controls which had no RPE degeneration (Scale Bar = 500 µm).

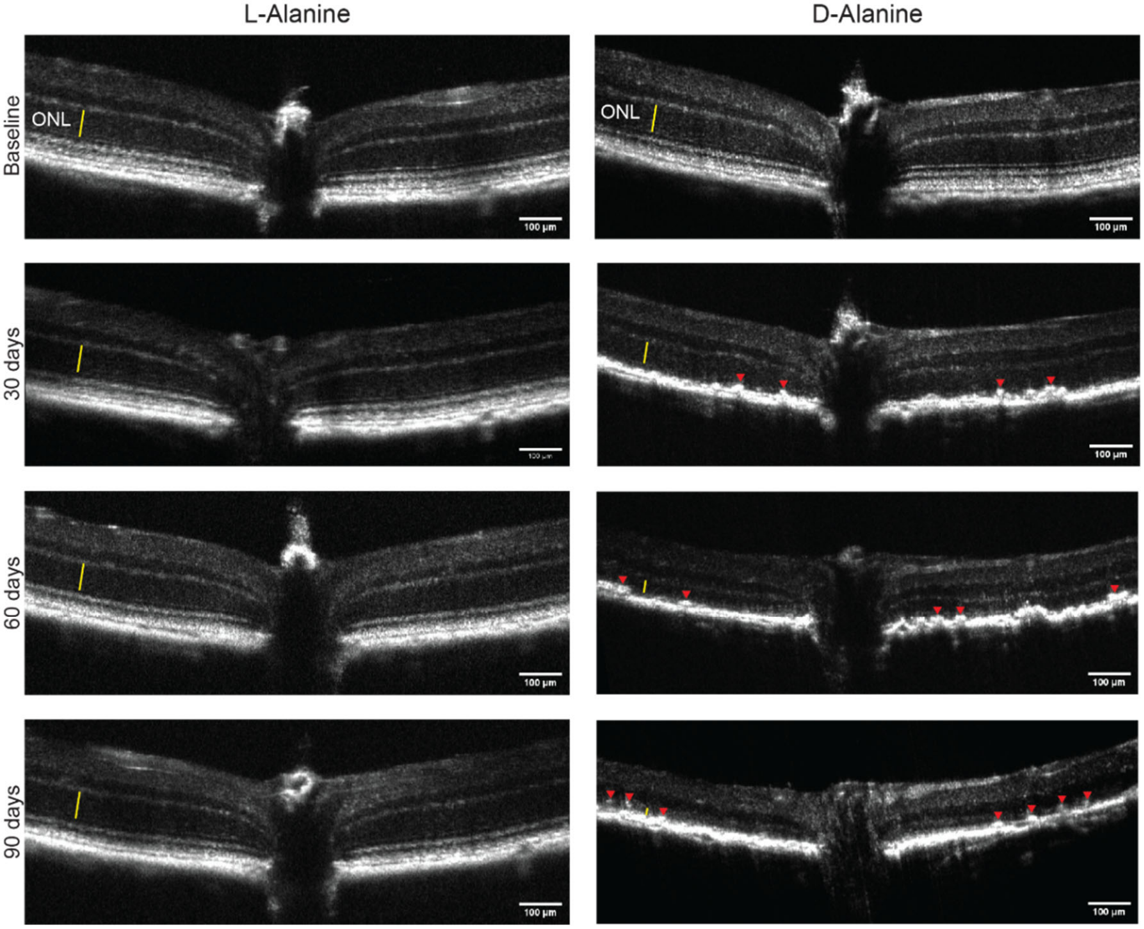


**Fig. S6: OCT images of DAAO-RPE mice.** DAAO-RPE animals were treated with D- or L-alanine for 90 days and OCT was performed at baseline, 30, 60, and 90 days of treatment. Red arrowheads indicate HRF (Scale Bar = 100 µm). Yellow lines indicate ONL thickness.

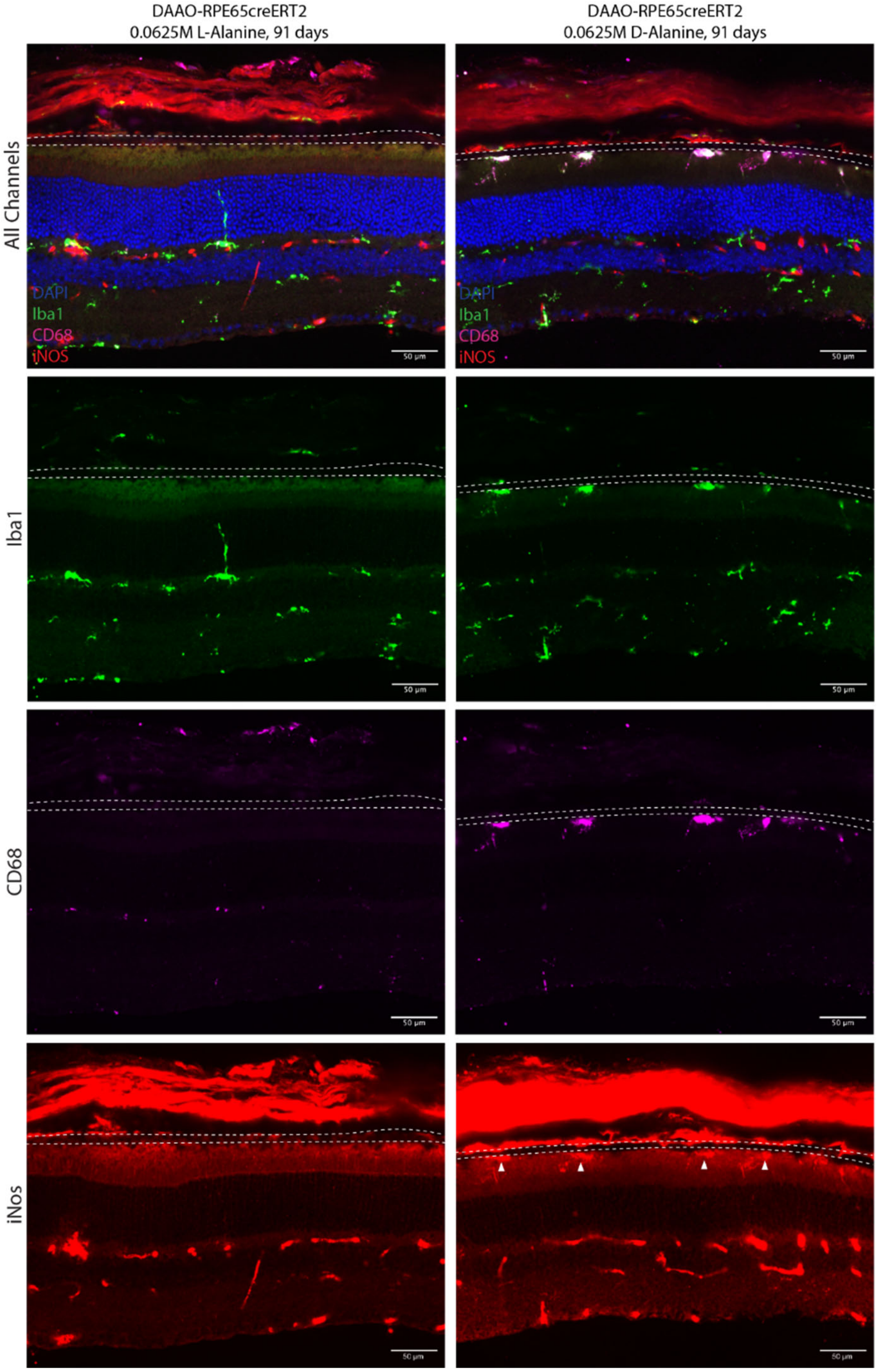



**Fig. S7: Microglia infiltration into the subretinal space.** Immunofluorescent staining of frozen sections of DAAO-RPE mice treated with 0.0625M D-alanine or L-alanine for 90 days. L-alanine control (Left) and D-alanine treated (right) samples were stained with DAPI (blue), Iba1 (green), CD68 (far red), iNOS (red). Images at the top show all channels, while green, far red, and red channels of the same image are shown separately in the rows below. The boundaries of the RPE are depicted by the dashed lines. White arrows in the iNos (red) channel indicate iNOS-positive signal, which is more difficult to detect due to background staining from blood vessels, likely resulting from the mouse-derived iNos antibody. (Scale Bar = 50 µm)

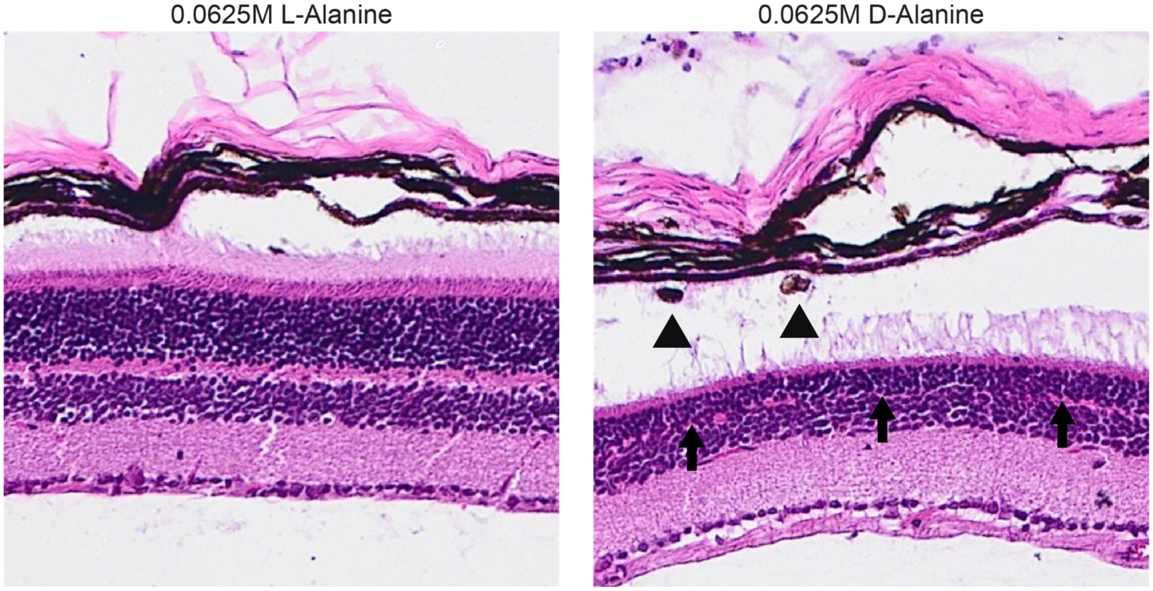



**Fig. S8: Pigmented cells in the subretinal space in D-alanine treated eyes of DAAO-RPE mice.** Paraffin embedded H&E stained sections of eyes from DAAO-RPE mice treated with 0.0625M D- or L-alanine for 91 days. Arrowheads indicate pigmented cells in the subretinal space. Note also the degenerated ONL (arrows).

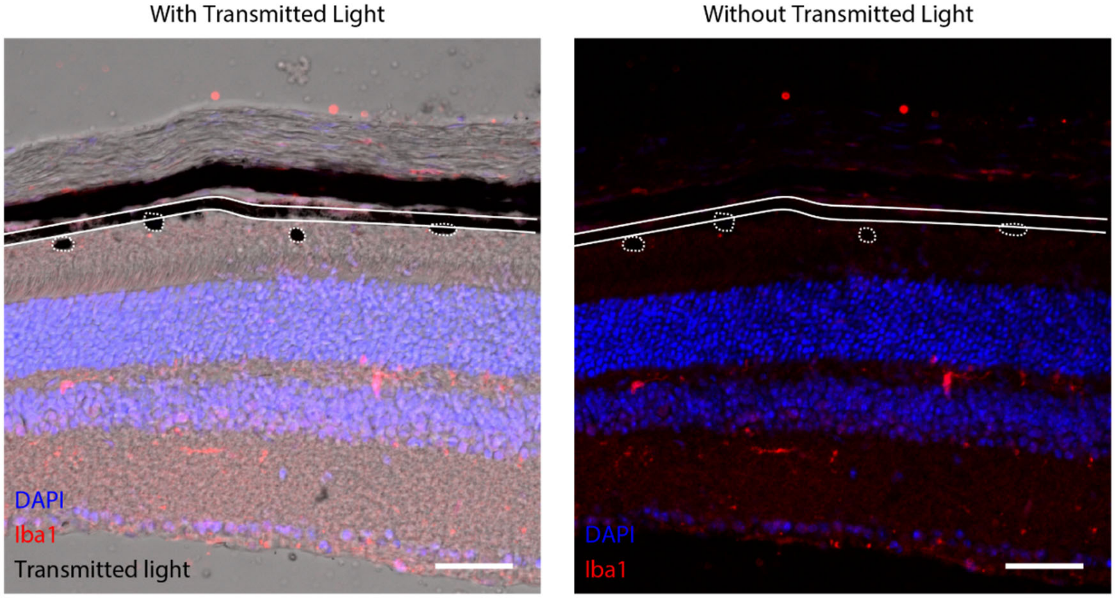



**Fig. S9: Pigmented cells in subretinal space are negative for Iba-1 staining in DAAO-RPE eyes.** Iba1 staining of DAAO-RPE mice treated with D-alanine for 30 days. RPE is outlined in solid white line. Iba1-negative pigmented cells are outlined in dashed white lines (Scale Bar = 50 µm)

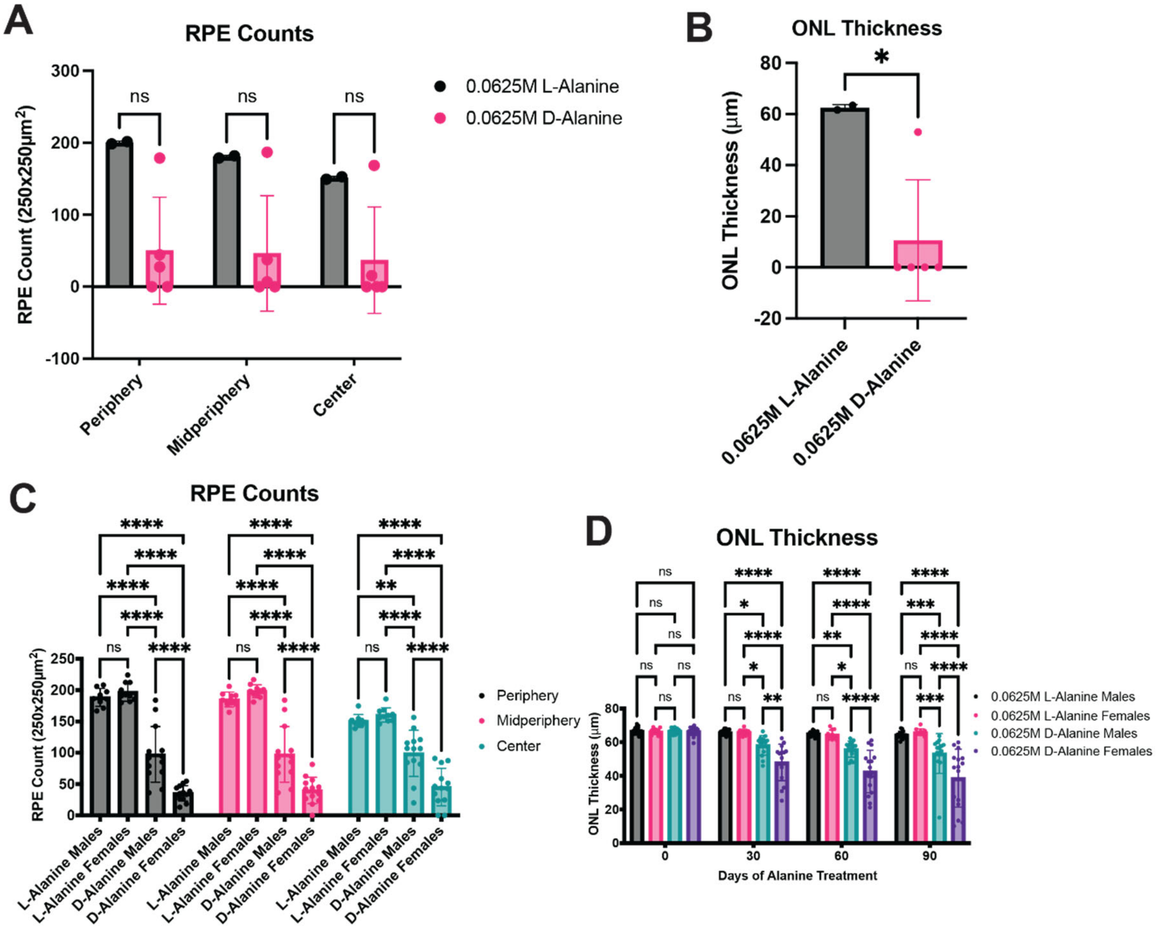


**Fig. S10: RPE count and ONL thickness of DAAO-RPE mice with 9 months of D-alanine treatment** DAAO-RPE animals were treated with 0.0625M L-alanine or D-alanine for 9 months and RPE counts were measured from phalloidin stained flatmounts and ONL thickness was measured by OCT. (A) RPE count after 9 months of alanine treatment. Data displayed as mean ± SD. Two-way ANOVA. (L-Alanine: n = 2, D-alanine: n = 5). (B) ONL thickness after 9 months of alanine treatment. Data displayed as mean ± SD. Mann-Whitney test, (L-Alanine: n = 2, D-alanine: n = 5). (C-D) For comparison, RPE counts and ONL thickness from DAAO-RPE animals treated with 0.0625M L-alanine or D-alanine for 90 days repeated from Fig. 1D and 2B (C) RPE count after 90 days of alanine treatment. Data displayed as mean ± SD. Two-way ANOVA, (D-Alanine Males: n = 13, D-alanine Females: n = 13, L-Alanine Males: n = 9, L-Alanine Females: n = 10). (D) ONL thickness after 0, 30, 60, or 90 days of treatment. Data displayed as mean ± SD. Two-way ANOVA, (D-Alanine Males: n = 14, D-alanine Females: n = 16, L-Alanine Males: n = 17, L-Alanine Females: n = 11)

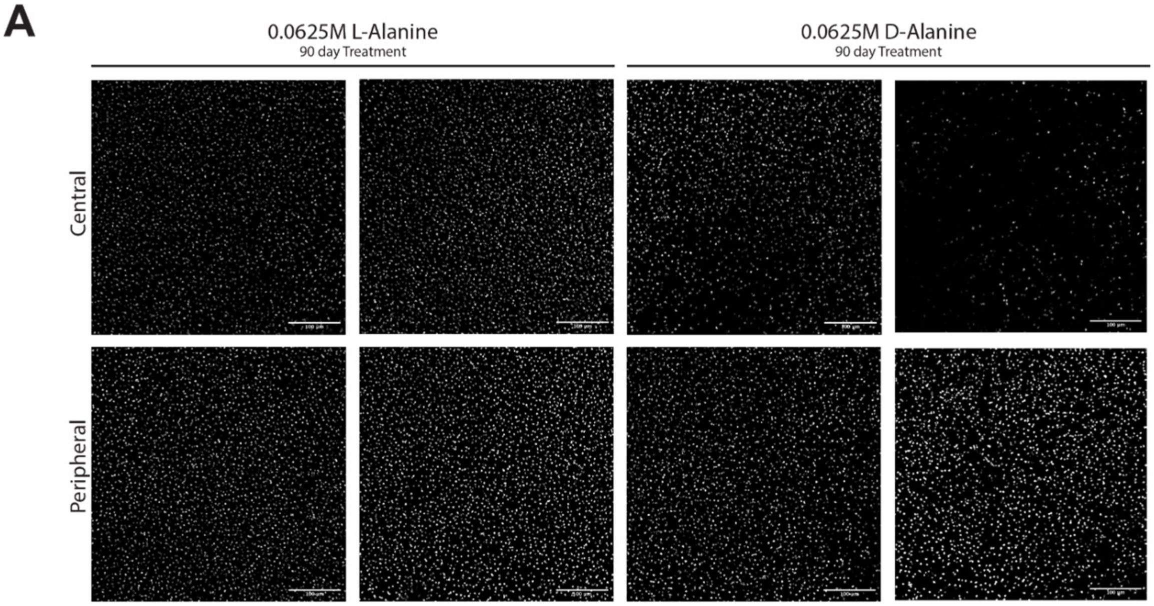


**Fig. S11: Detection of cone photoreceptors in retinal flatmounts of the D-alanine or L-alanine treated DAAO-RPE model.** (A) Examples of retinal flatmounts stained with cone arrestin ISH probes from DAAO-RPE mice treated with 0.0625M L-alanine or D-alanine for 90 days. Two animals are shown per condition, central and peripheral examples in each column are from different animals. (Scale Bar = 100 µm)

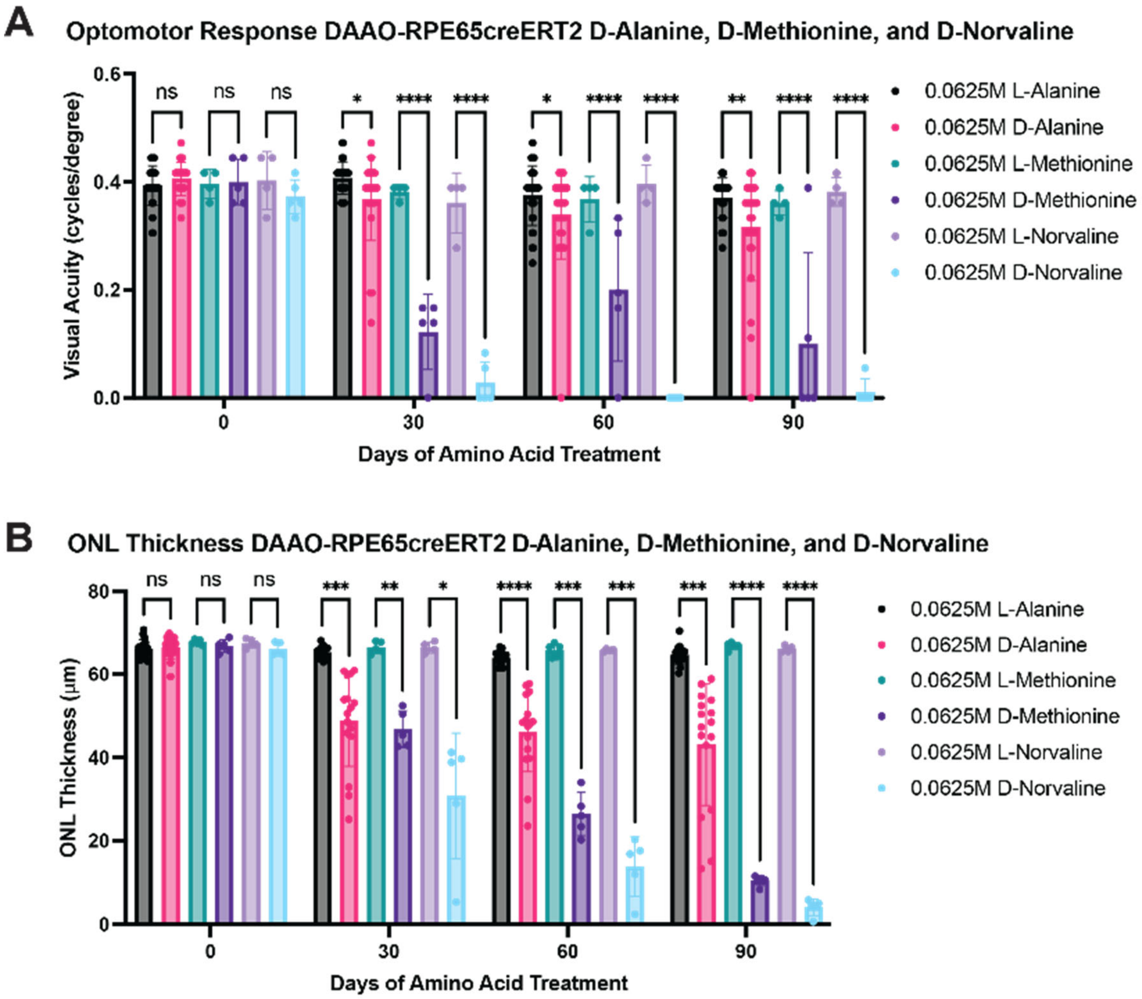



**Fig. S12: Assay of D-alanine, D-norvaline, and D-methionine treatment in the DAAO-RPE model** (A) optomotor response (L-Alanine: n = 27, D-Alanine: n = 26, L-Methionine: n = 4, D-Methionine: n = 5, L-Norvaline: n = 4, D-Norvaline: n = 5) (B) ONL thickness measured from OCT images (L-Alanine: n = 18, D-Alanine: n = 16, L-Methionine: n = 5, D-Methionine: n = 5, L-Norvaline: n = 4, D-Norvaline: n = 5). Data displayed as mean ± SD. Two-way ANOVA, ns = not significant, *$p < 0.05$, **$p < 0.01$, ***$p < 0.001$, ****$p < 0.0001$.

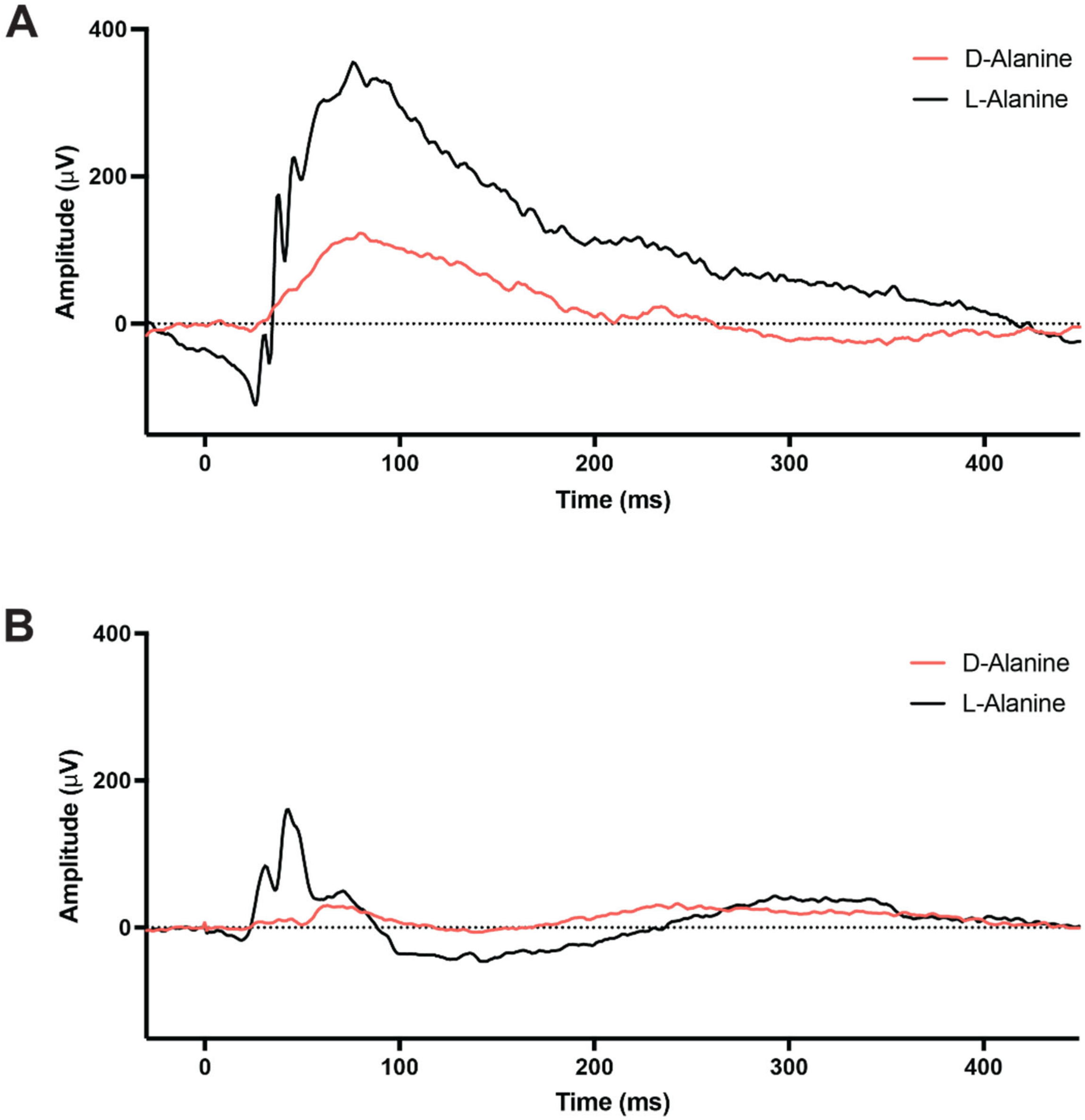


**Fig. S13: ERG assay of the D-alanine and L-alanine treated DAAO-RPE mice.**
Representative ERG traces of DAAO-RPE mice treated with 0.0625M L-alanine or D-alanine for 90 days. (A) Scotopic erg (0.1 cd) (B) Photopic erg (10 cd). Quantitation shown in Figure 3.

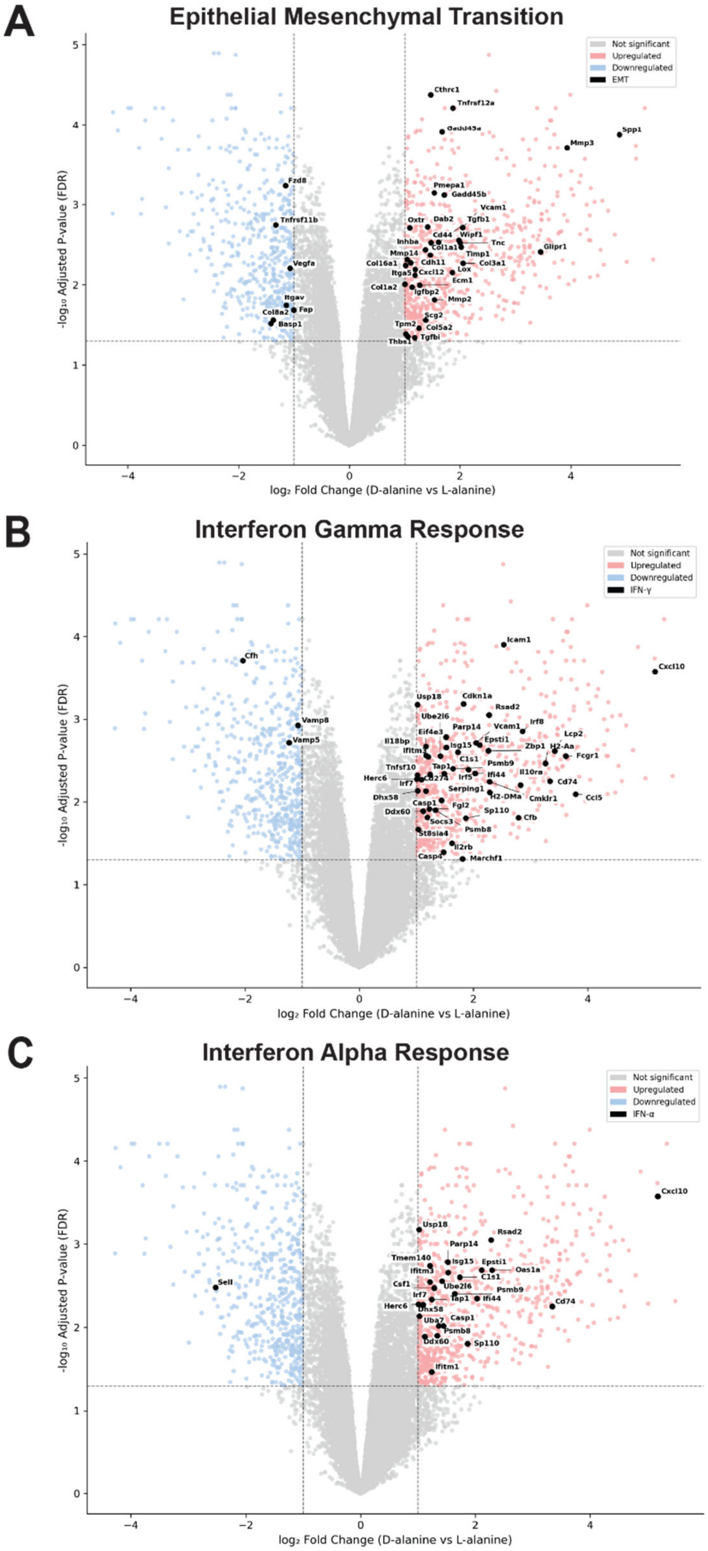


**Fig. S14: Bulk RNA-seq of RPE from DAAO-RPE mice** (A) Epithelial mesenchymal transition (EMT) (B) Interferon gamma response (C) Interferon alpha response (MSigDB v2024.1.Mm). Genes upregulated with D-alanine treatment relative to L-alanine control are displayed on the right and genes upregulated in the L-alanine control are displayed on the left. (D-Alanine: n = 5, L-Alanine: n=5).

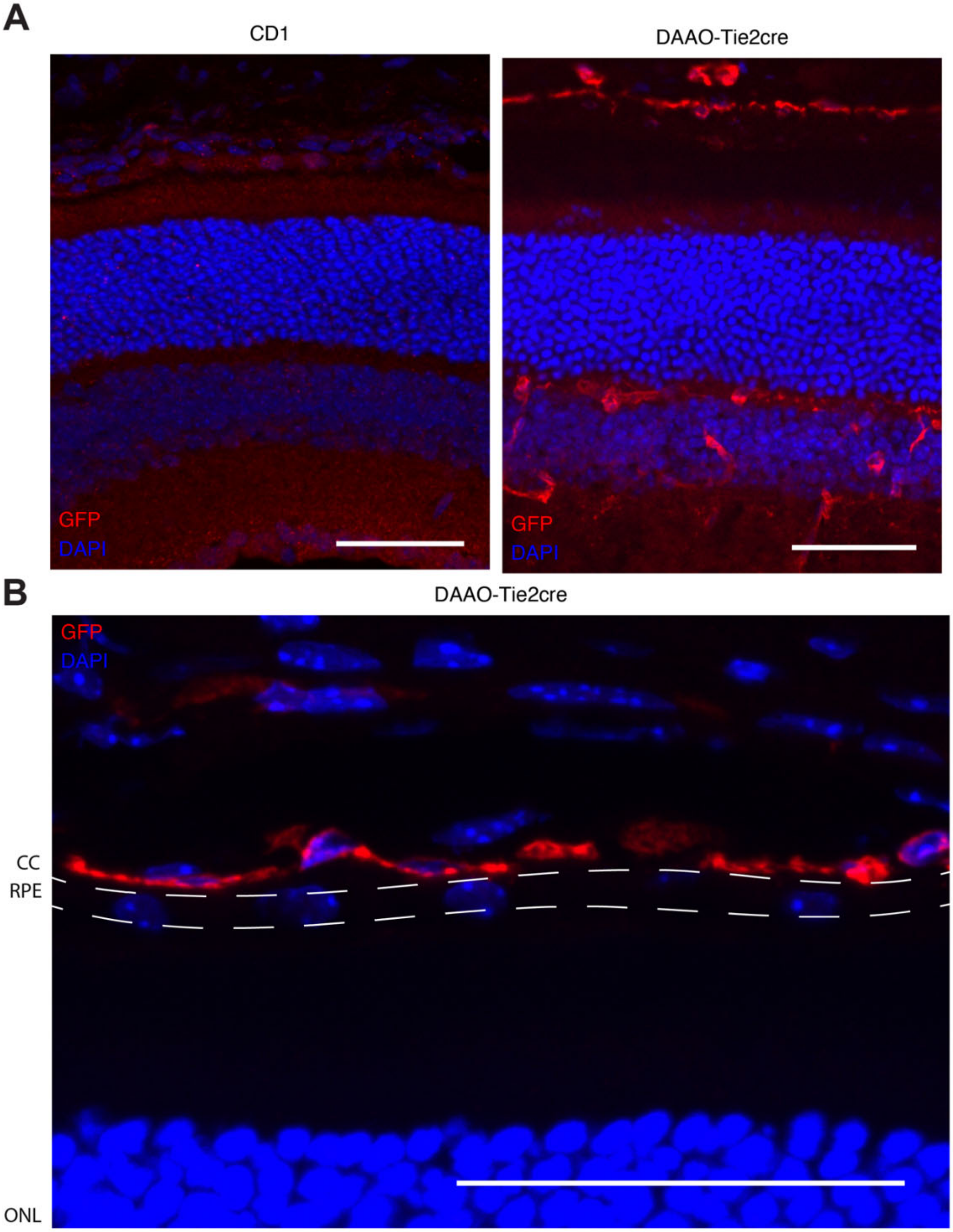


**Fig. S15: Immunofluorescent staining for GFP in DAAO-BV mice** (A) Immunofluorescent staining of frozen sections from wildtype (CD1), and DAAO-BV stained with anti-GFP antibody and DAPI (Scale Bar = 50 μm) (B) Enlarged image of DAAO-BV section (Scale Bar = 50 μm). CC = choriocapillaris, RPE = Retinal pigment epithelium, ONL = Outer nuclear layer.

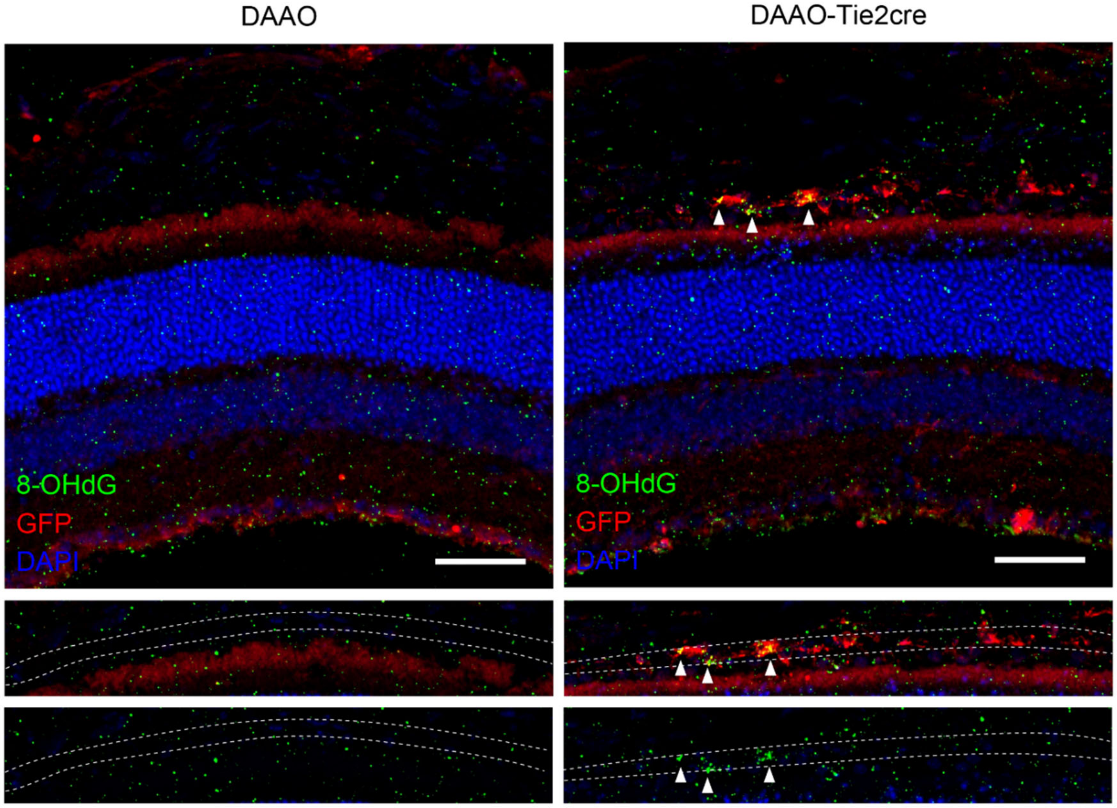


**Fig. S16: Assay of oxidative damage in D-alanine treated DAAO-BV mice.** Frozen sections of eyes from DAAO only or DAAO-BV mice treated with 0.1M D-alanine for 90 days stained with anti-8-Hydroxyguanosine (anti-8-OHdG) antibody. The dashed lines indicate the choriocapillaris. (Scale Bar = 50 µm)

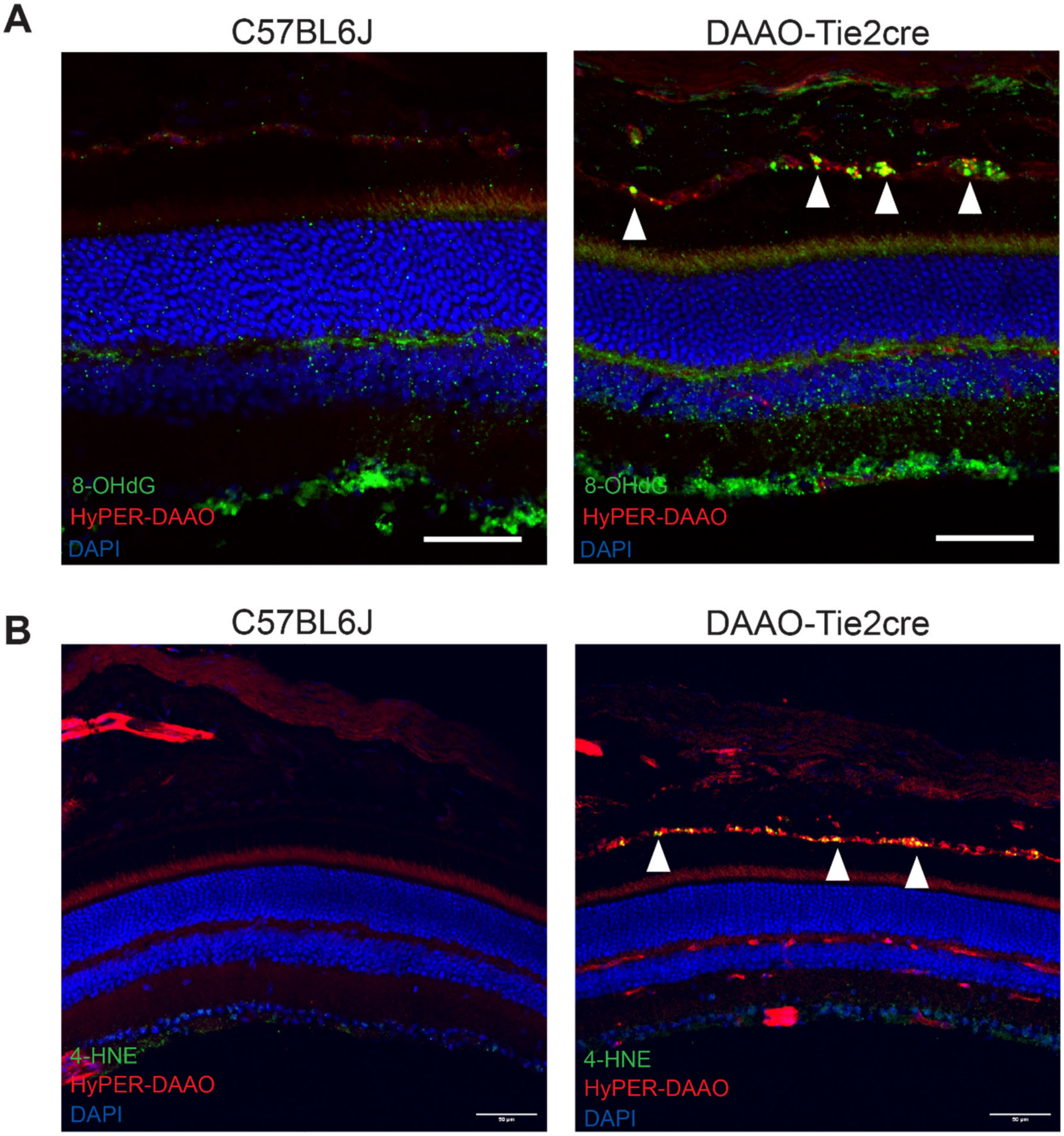


**Fig. S17: Assay of oxidative damage markers in 0.75M D-alanine treated DAAO-BV mice.** Frozen sections of eyes from DAAO-BV mice treated with 0.75M D-alanine for 90 days or age matched C57BL6J mice stained with (A) anti-8-OHdG antibody (B) anti-4-Hydroxynonenal (anti-4-HNE) antibody (Scale Bar = 50 µm)

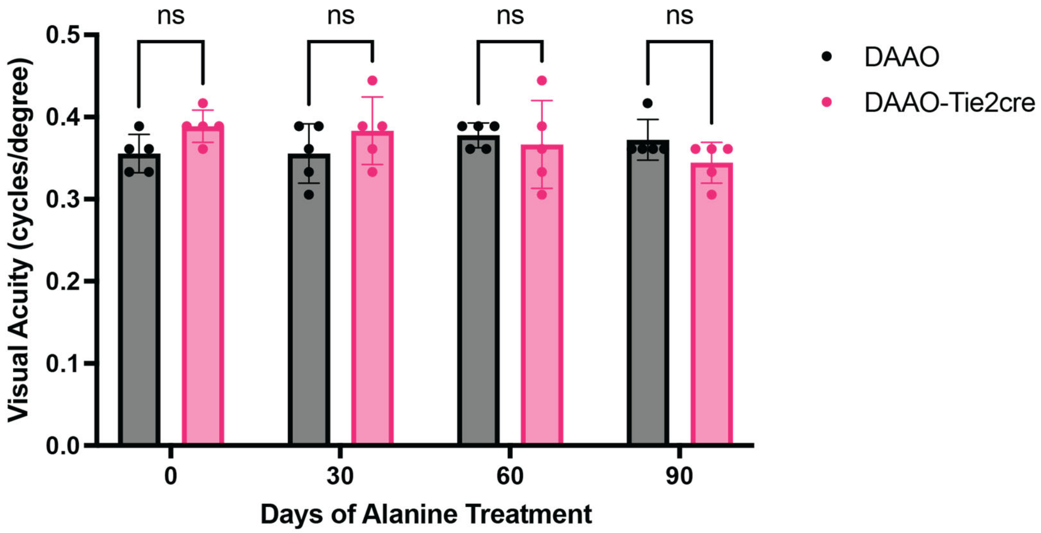


**Fig. S18: Optomotor assay for visual acuity in DAAO-BV mice treated with 0.1M D-alanine.** DAAO-BV and DAAO only animals were treated with 0.1M D-alanine for 90 days and visual acuity was measured by optomotor assay. Data displayed as mean ± SD. Two-way ANOVA, (DAAO: $n = 5$, DAAO-Tie2cre: $n = 5$), ns = not significant, *$p < 0.05$, **$p < 0.01$, ***$p < 0.001$, ****$p < 0.0001$.

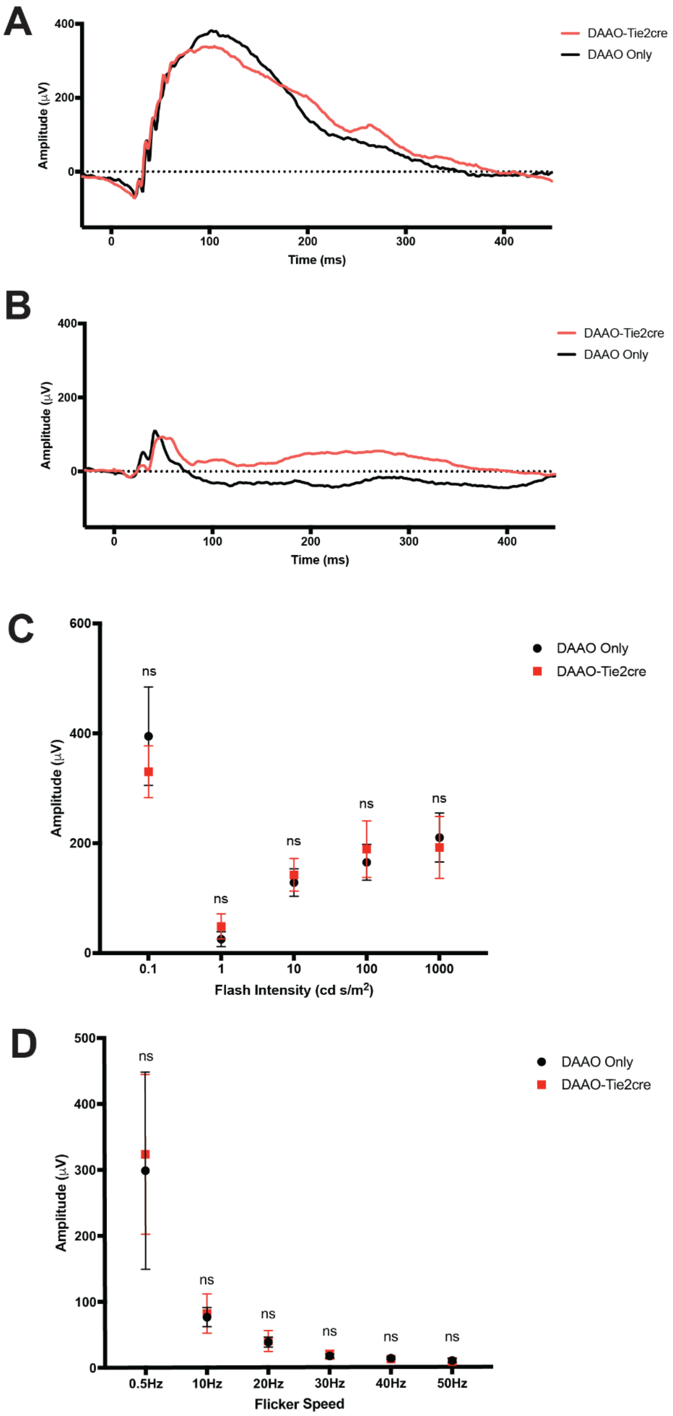


**Fig. S19: ERG assay of D-alanine treated DAAO-BV mice.** (A-B) Representative ERG traces of DAAO-BV mice and DAAO only mice treated with 0.1M D-alanine for 90 days. (A) Scotopic erg (0.1 cd) (B) Photopic erg (10 cd). (C-D) Quantification of ERG b-wave and peak-to-trough amplitudes in DAAO-BV mice treated with 0.1M D-alanine for 90 days (A) b-wave amplitudes from scotopic and photopic ERG. (B) Peak-to-trough amplitudes from flicker ERG. Data displayed as mean ± SD Multiple t-test, n = 5 per condition, (DAAO: n = 5, DAAO-Tie2cre: n = 5), $*p < 0.05$, $**p < 0.01$, $***p < 0.001$, $****p < 0.0001$.

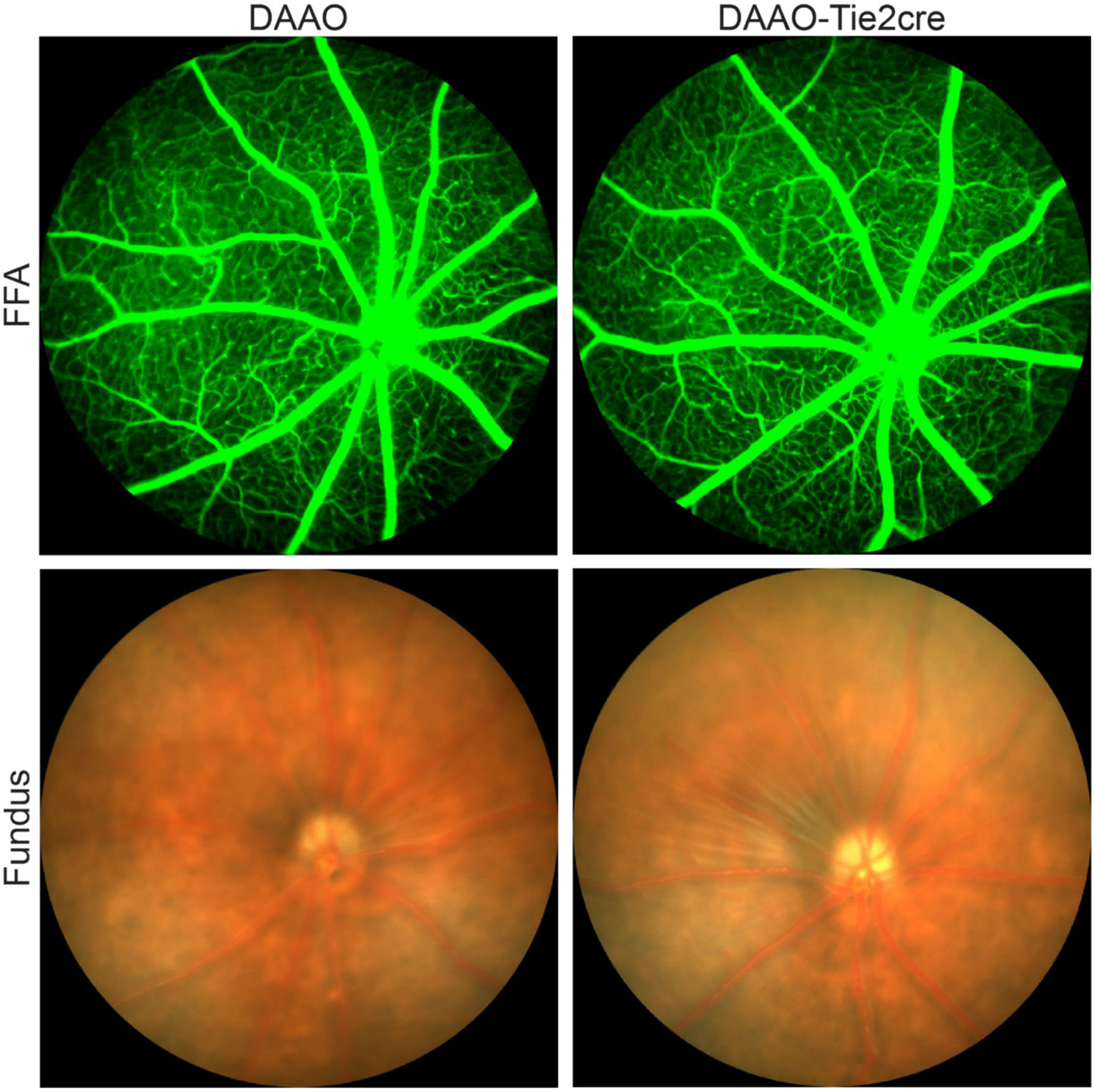



**Fig. S20: Assay of fluorescein distribution in 0.1M D-alanine treated DAAO-BV mice.** FFA from DAAO-BV or DAAO only mice treated with 0.1M D-alanine for 80 days.

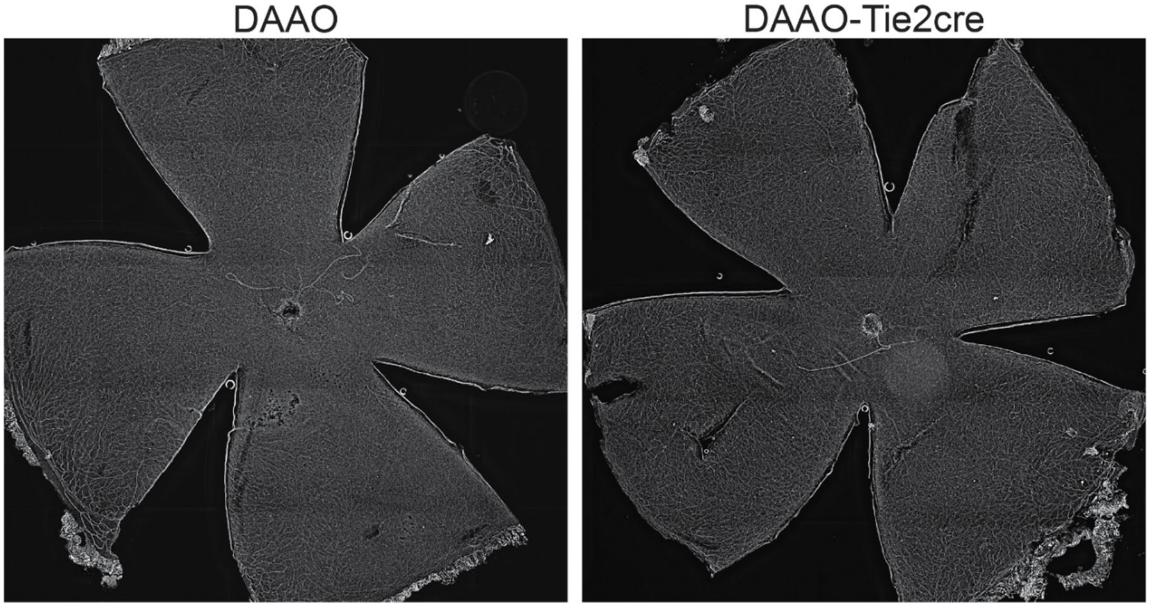


**Fig. S21: Assay of biotin extravasation into the tissue by injection of sulfo-NHS-biotin into D-alanine treated DAAO-BV mice.** Retinal flatmounts of sulfo-NHS-biotin injected DAAO-BV or DAAO only mice which were treated with 0.1M D-alanine for 90 days, stained with Streptavidin-TexasRed, which would give a white stain, to visualize biotin distribution.

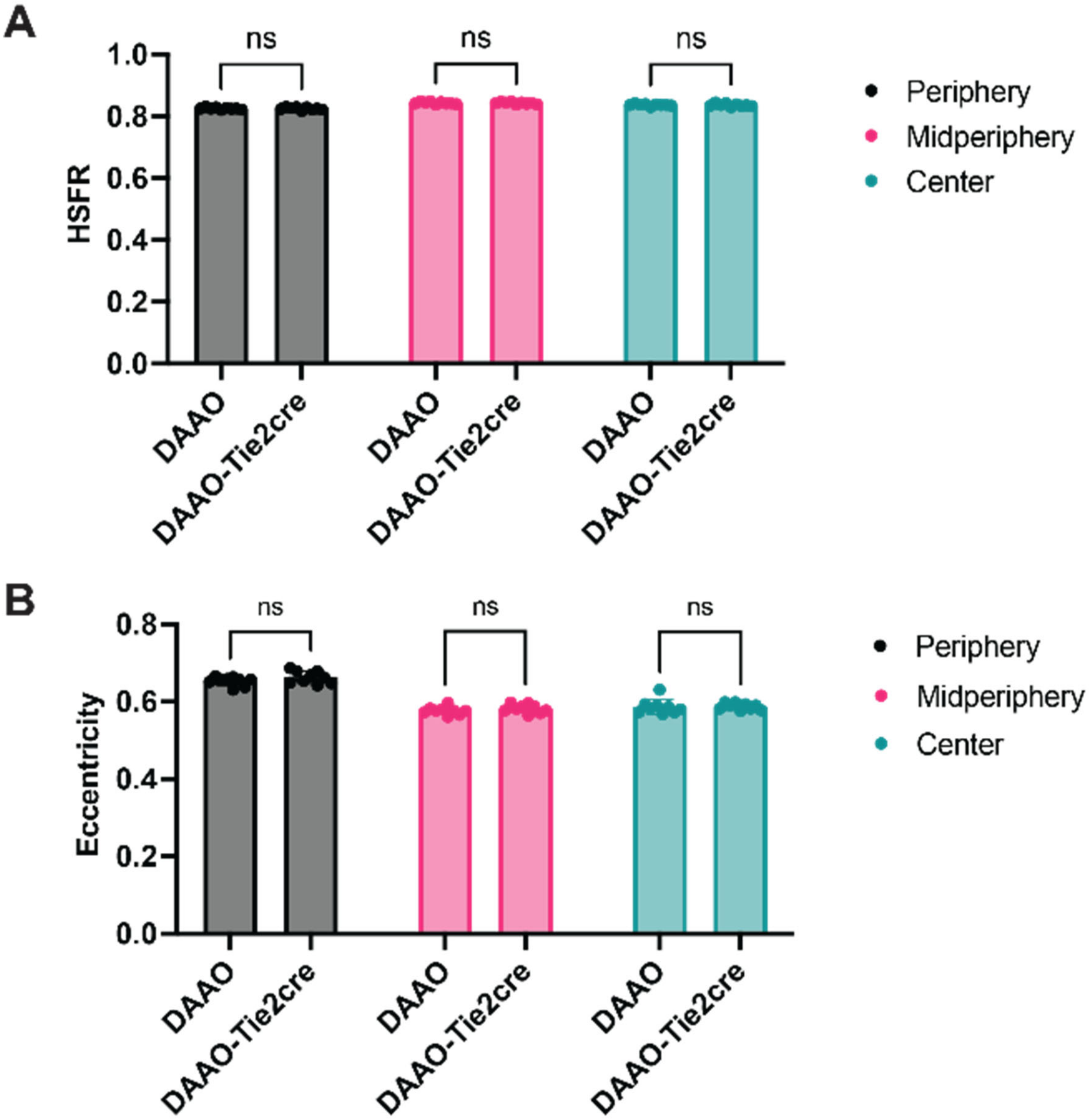


**Fig. S22: Quantification of RPE shape in DAAO-BV mice treated with 0.1M D-alanine for 91 days.** RPE flat mounts were stained with phalloidin and images were analyzed for (A) hexagonality and (B) eccentricity using ImageJ. Data displayed as mean ± SD. Two-way ANOVA, (DAAO: $n = 9$, DAAO-Tie2cre: $n = 9$), ns = not significant, *$p < 0.05$, **$p < 0.01$, ***$p < 0.001$, ****$p < 0.0001$.

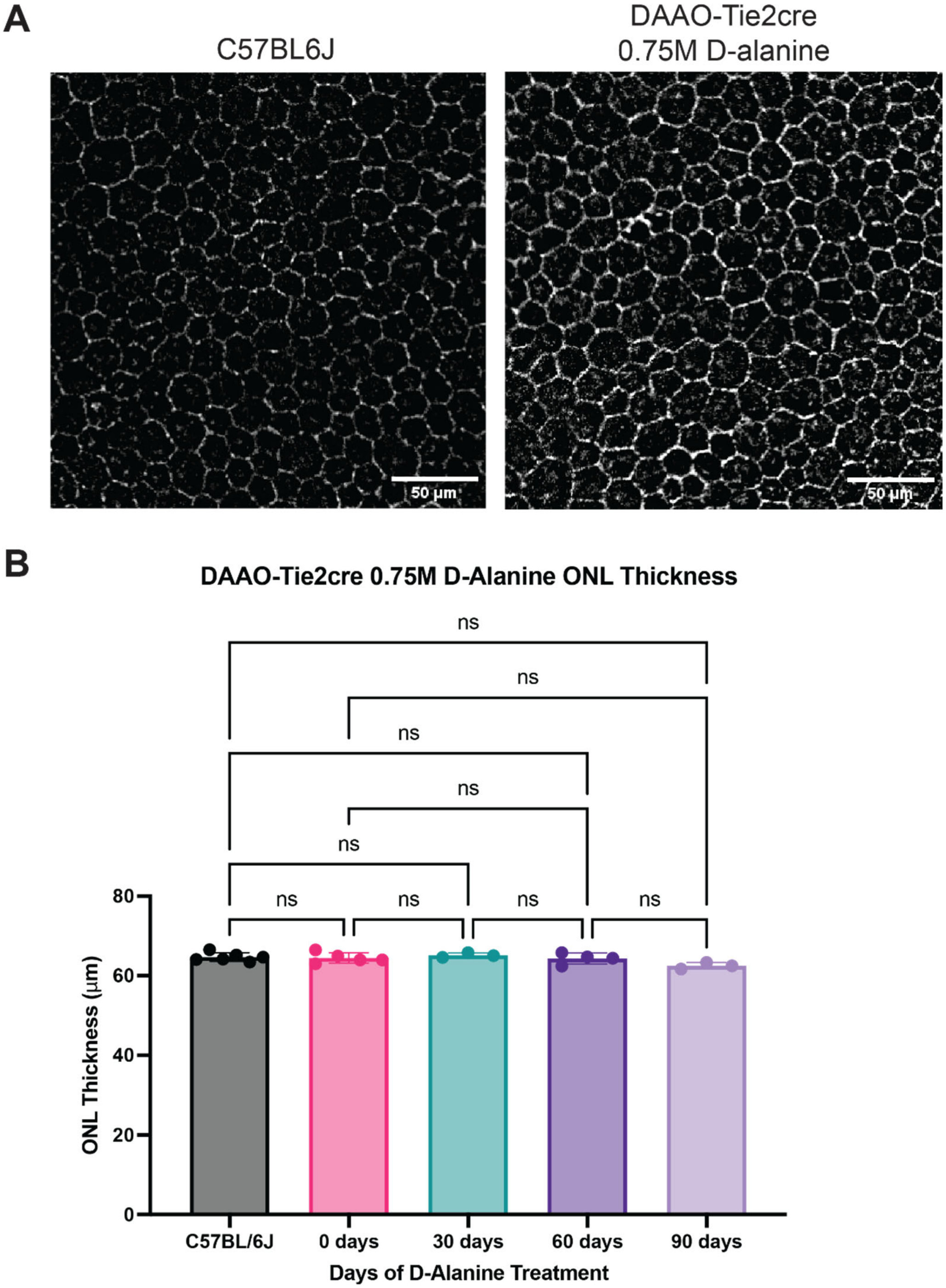


**Fig. S23: Assay of RPE and ONL thickness in DAAO-BV mice treated with 0.75M D-alanine.** (A) Phalloidin stained RPE flatmounts of DAAO-BV animals treated with 0.75M D-alanine for 60 days. (Scale Bar = 50 µm) (B) ONL thickness measurements of DAAO-Tie2cre animals treated with 0.75M D-alanine and C57BL6J as control. Measurements were taken from OCT images. Data displayed as mean ± SD. One-way ANOVA, (C57BL/6J: n = 6, D-Alanine 0 days: n = 5, 30 days: n = 3, 60 days: n = 4, 90 days: n = 3), ns = not significant.

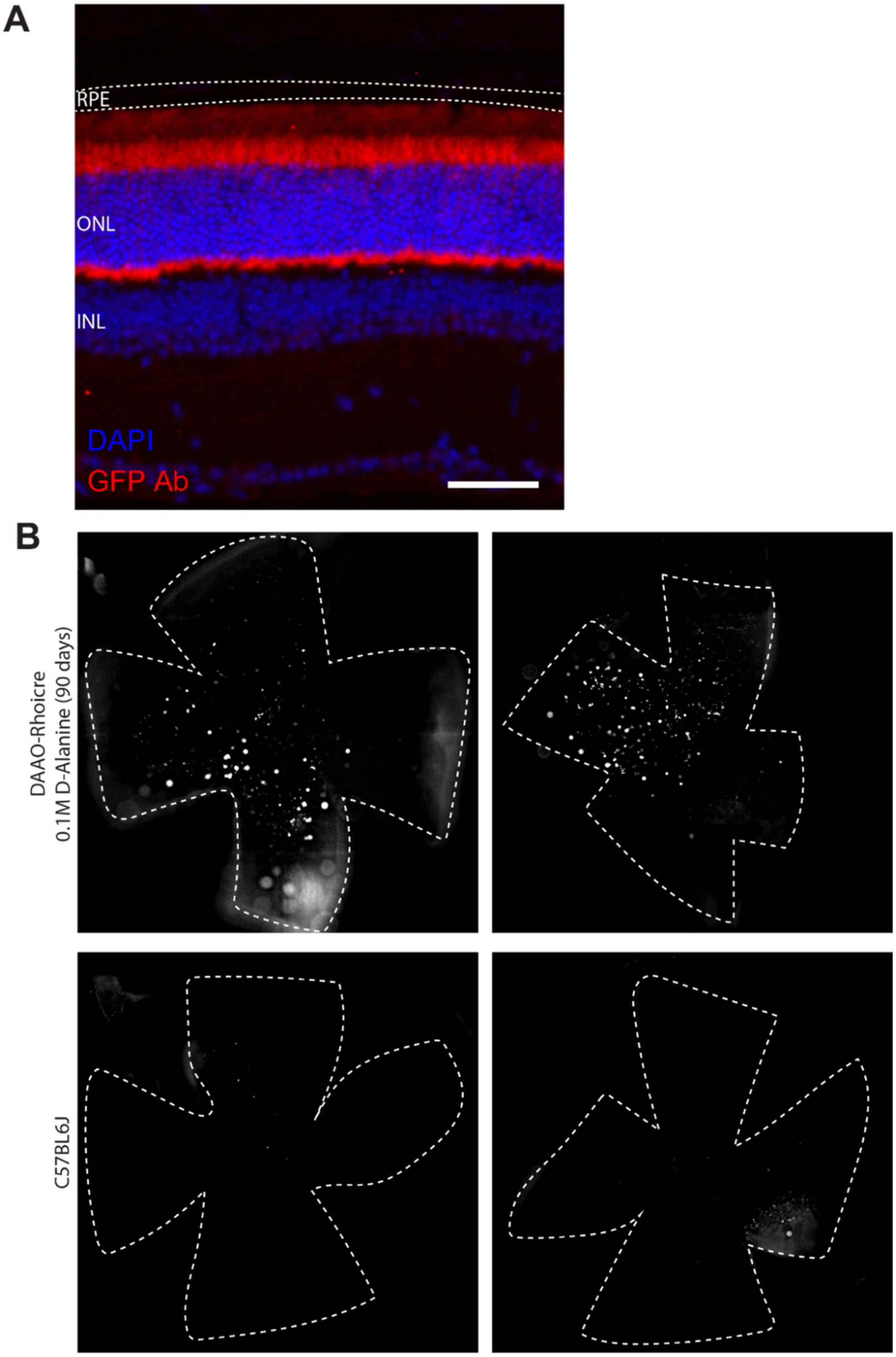


**Fig. S24: Immunofluorescent staining for DAAO in DAAO-ROD model** (A) Frozen sections of DAAO-ROD mice stained with anti-GFP and DAPI to determine cell-type specificity of HyPER-DAAO expression (Scale Bar = 50 µm). (B) CellROX staining of retinal flatmounts from DAAO-ROD animals treated with 0.1M D-alanine for 90 days or an age matched C57BL6 control. Fluorescent puncta indicate areas of ROS.

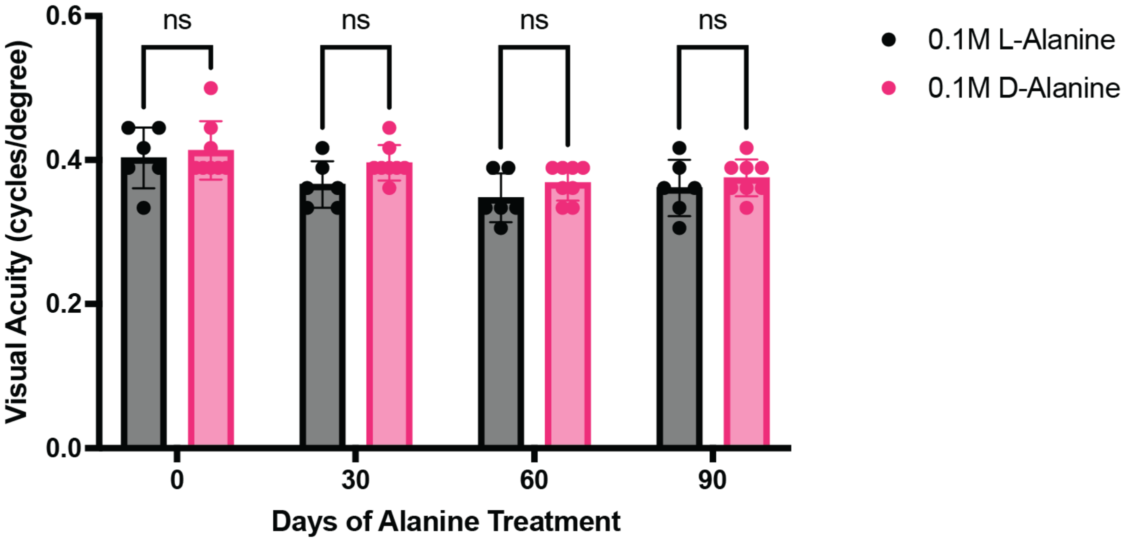


**Fig. S25: Optomotor assay of DAAO-ROD mice treated with 0.1M D-alanine or L-alanine.** DAAO-ROD animals were treated with 0.1M D- or L-alanine for 90 days and visual acuity was measured by optomotor assay. Data displayed as mean ± SD. Two-way ANOVA, (L-Alanine: n = 6, D-Alanine: n = 8), ns = not significant, *$p < 0.05$, **$p < 0.01$, ***$p < 0.001$, ****$p < 0.0001$.

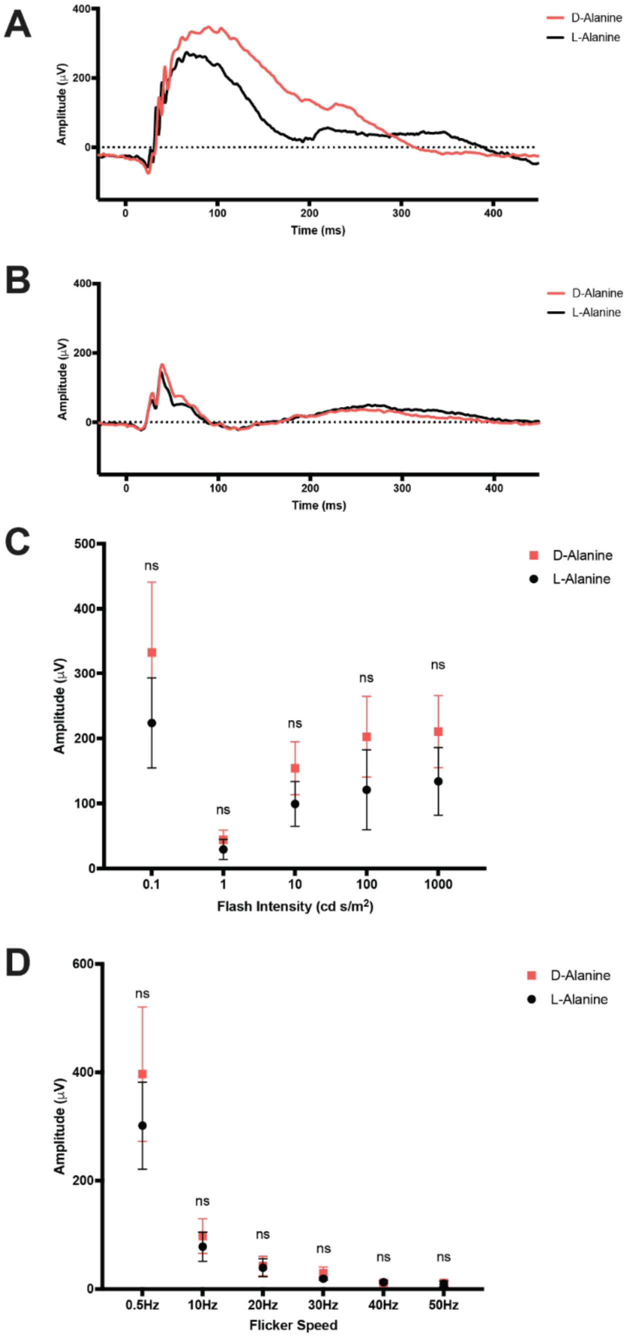


**Fig. S26: ERG in DAAO-ROD animals treated with 0.1M D-alanine or L-alanine for 90 days**
(A-B) ERG traces of DAAO-ROD mice treated with 0.1M D- or L-alanine for 90 days. (A) Scotopic erg (0.1 cd) (B) Photopic erg (10 cd). (C) b-wave amplitudes from scotopic and photopic ERG. (D) Peak-to-trough amplitudes from flicker ERG. Data displayed as mean ± SD. Multiple t-test, (L-Alanine: $n = 6$, D-Alanine: $n = 8$), ns = not significant, *$p < 0.05$, **$p < 0.01$, ***$p < 0.001$, ****$p < 0.0001$.

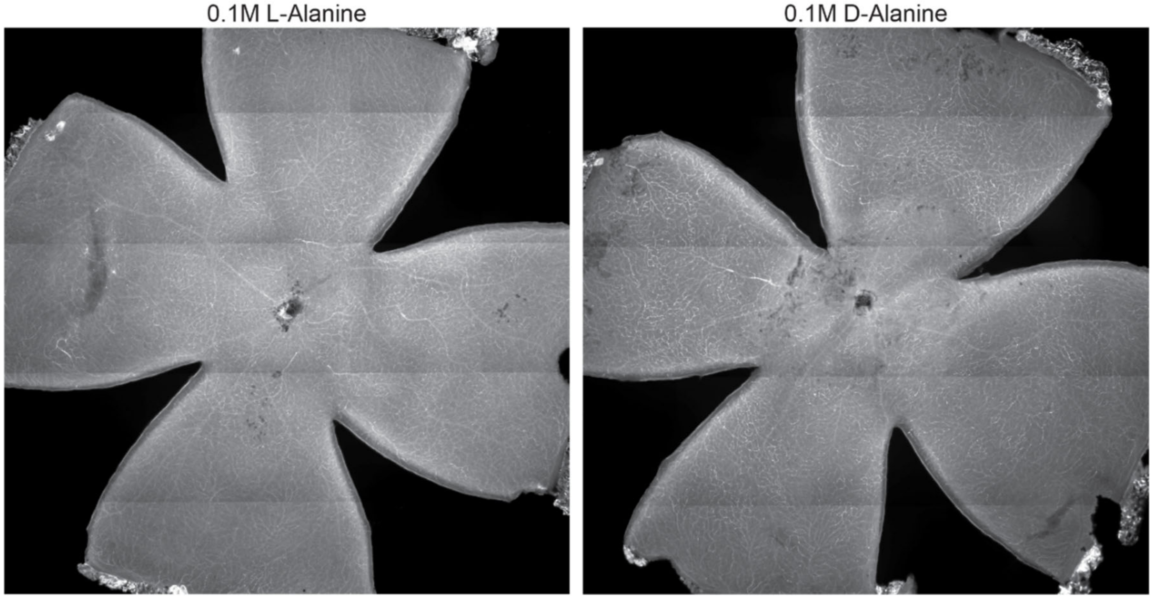


**Fig. S27: Assay for biotin extravasation into the tissue in D-alanine and L-alanine treated DAAO-ROD mice.** Retinal flatmounts of sulfo-NHS-biotin injected DAAO-ROD mice which were treated with 0.1M D- or L-alanine for 90 days and then stained with Streptavidin-Texas Red.

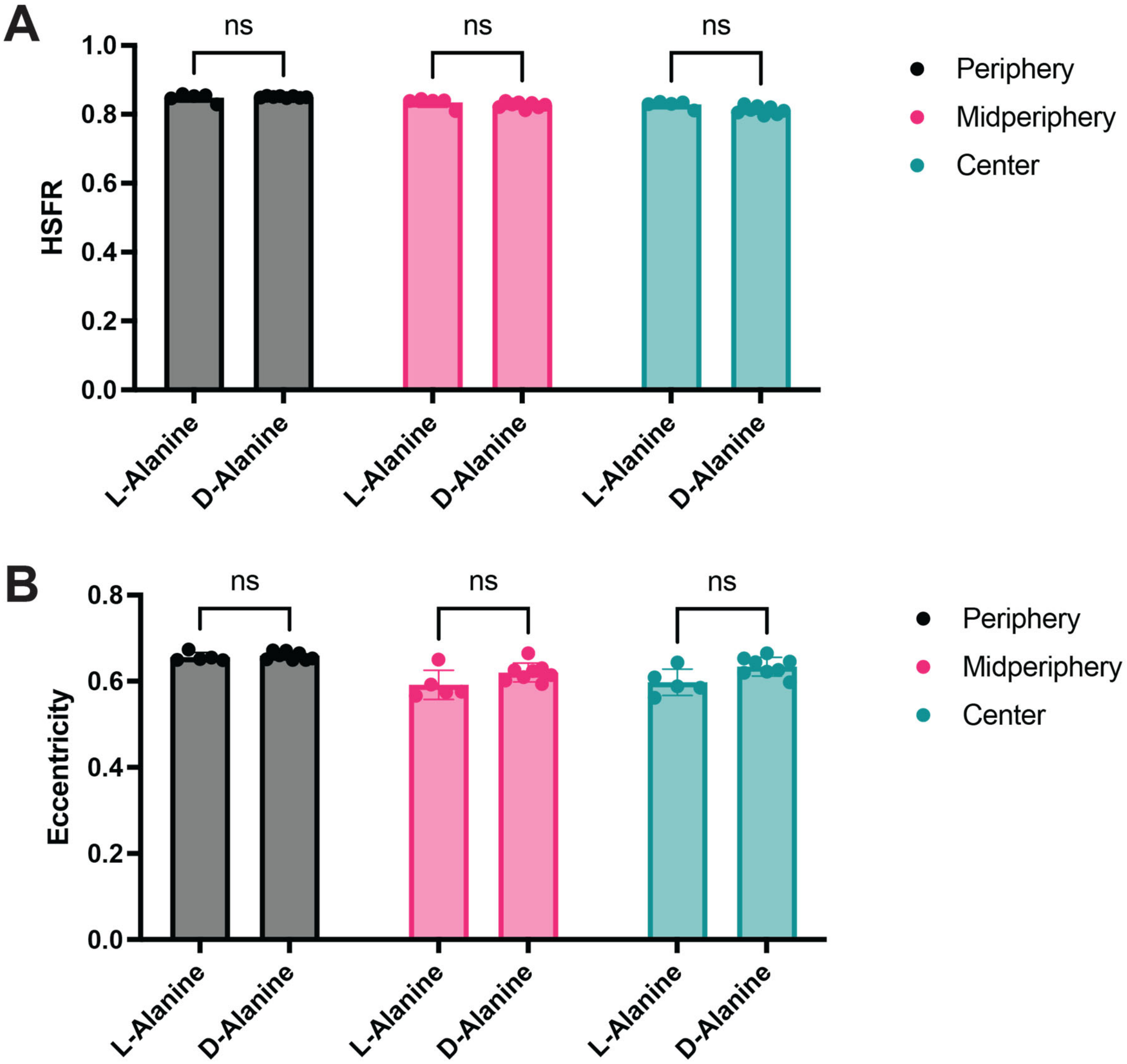


**Fig. S28: Quantification of RPE shape from DAAO-ROD mice treated with D-alanine or L-alanine for 91 days.** RPE flat mounts were stained with phalloidin and images were analyzed for (A) hexagonality and (B) eccentricity using ImageJ. Data displayed as mean ± SD. Two-way ANOVA, (L-Alanine: $n = 5$, D-Alanine: $n = 8$), ns = not significant, *$p < 0.05$, **$p < 0.01$, ***$p < 0.001$, ****$p < 0.0001$.

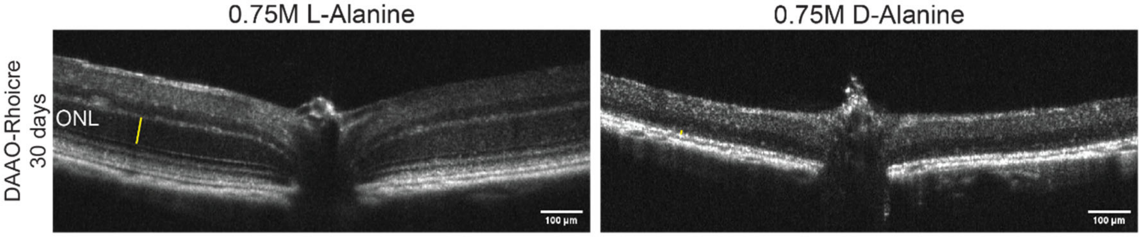



**Fig. S29: Higher concentration of D-alanine in DAAO-rod mice resulted in retinal thinning.** Representative OCT images of DAAO-ROD mice treated with 0.75M D- or L-alanine for 30 days (Scale Bar = 100 µm). Yellow lines indicate ONL thickness.

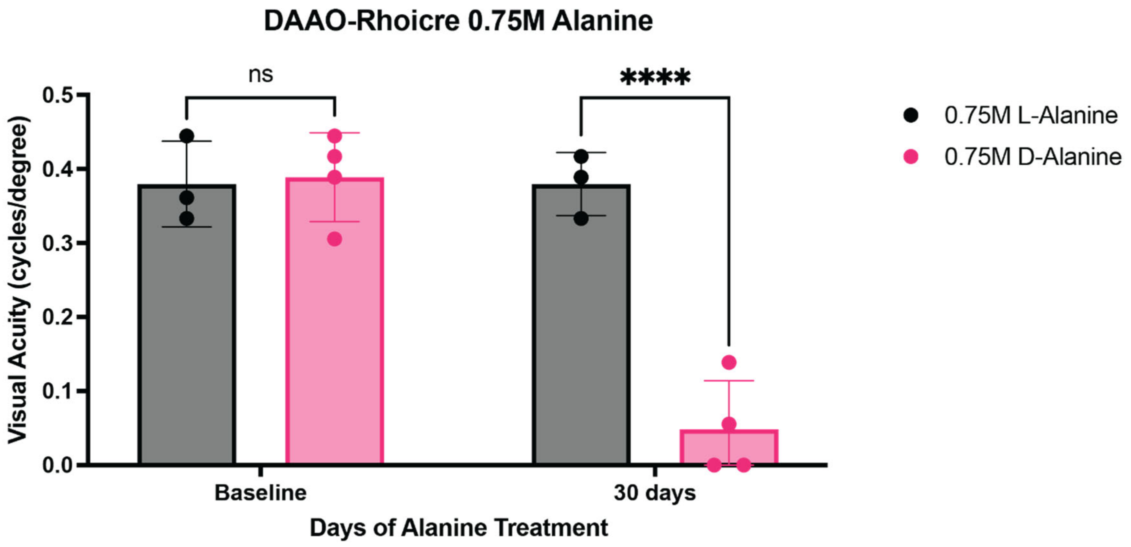


**Fig. S30: Optomoter assay of visual acuity in DAAO-ROD animals treated with 0.75M D-alanine or L-alanine.** Optomotor response was performed on DAAO-ROD mice treated with 0.75M D- or L-alanine at baseline (immediately before alanine treatment) and after 30 days of treatment. Data displayed as mean ± SD. Two-way ANOVA, (L-Alanine: $n = 3$, D-Alanine: $n = 4$), ns = not significant, *$p < 0.05$, **$p < 0.01$, ***$p < 0.001$, ****$p < 0.0001$.

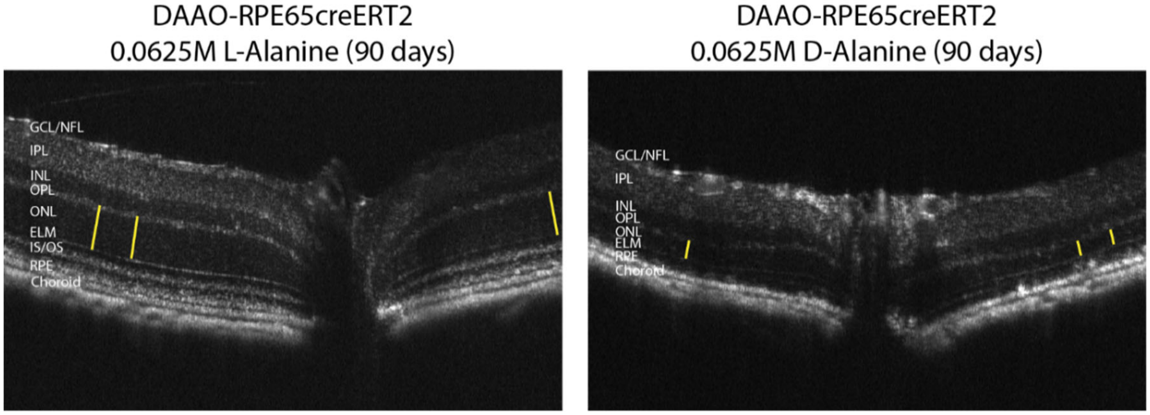


**Fig. S31: Outer nuclear layer (ONL) thickness measurements from OCT images in ImageJ.** The ONL layer between the outer plexiform layer (OPL) and external limiting membrane (ELM) was used for measurement. GCL = Ganglion cell layer, IPL = Inner plexiform layer, INL = Inner nuclear layer, OPL = outer plexiform layer, ONL = Outer nuclear layer, ELM = External limiting membrane, IS/OS = Inner and outer segment, RPE = Retinal pigment epithelium. Yellow lines indicate area of measurement.

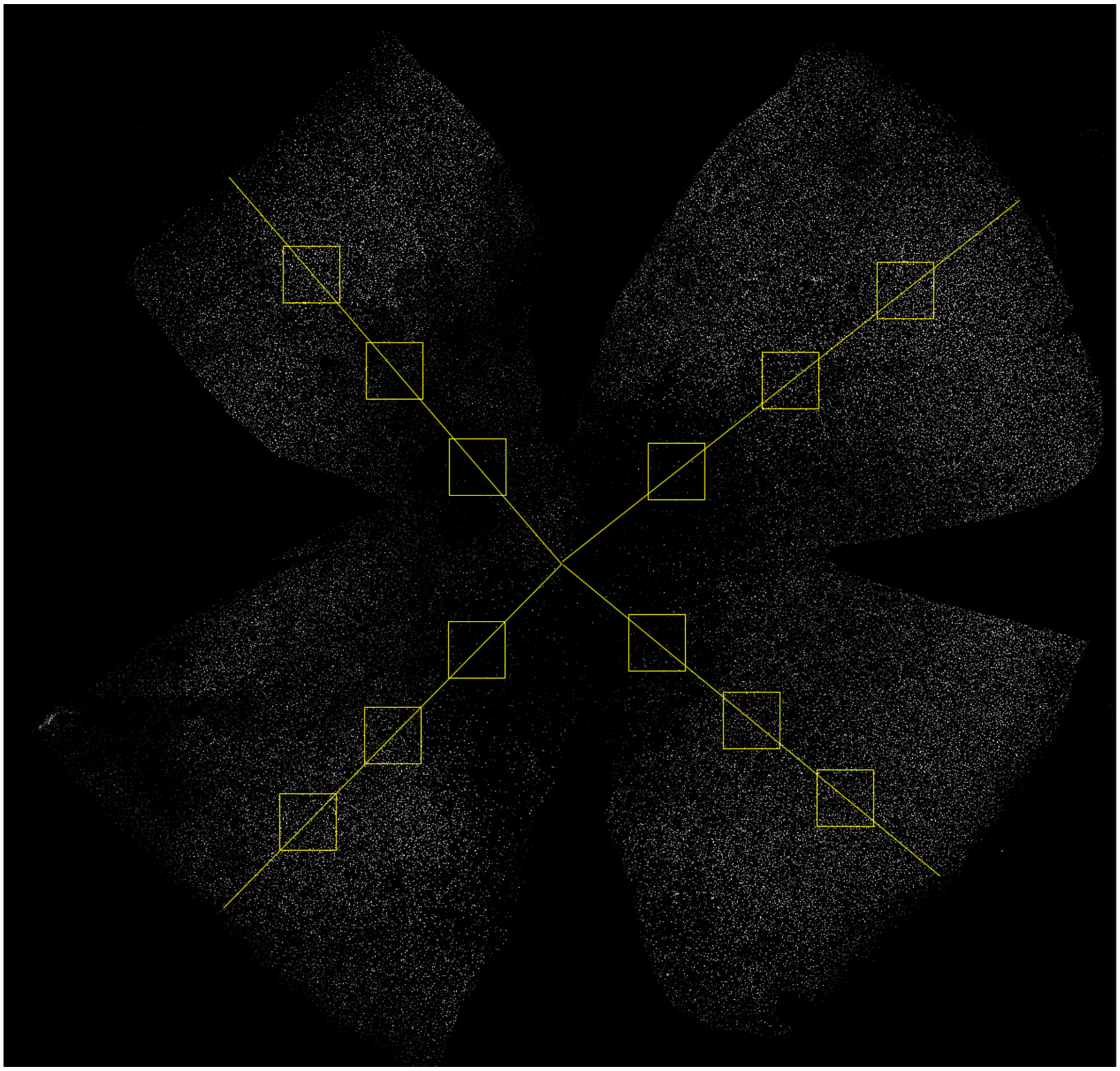

**Fig. S32: Cone quantification from retinal flatmounts.** Retinal flatmounts were stained with cone arrestin (CAR) HCR probes. CAR+ cells were counted in the center, midperiphery, and periphery of the flatmount by defining square 250 x 250 $μm^2$ ROIs in the periphery (1/4 distance of the line from the outer edge of the flatmount), midperiphery (1/2 distance), and center (3/4 distance), counting the cones in each ROI and averaging the values in each region.

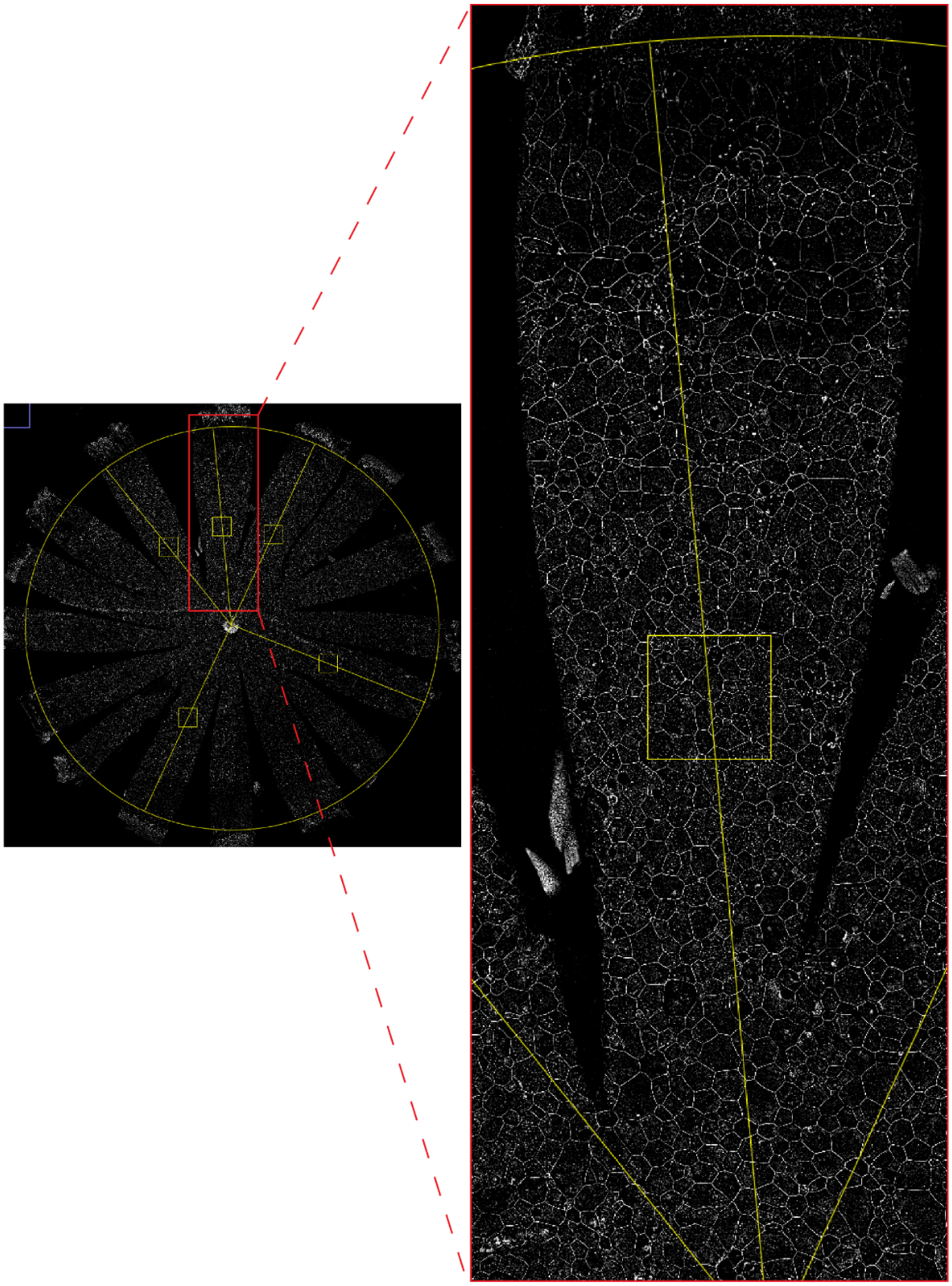

**Fig. S33: Defining the ROI for RPE quantification from RPE flatmounts.** RPE flatmounts were stained with phalloidin to visualize the RPE cell boundaries. A circle was drawn around the RPE flatmount to mark the boundary. Five lines were drawn from the boundary to the optic nerve head and square 250 x 250 $µm^2$ ROIs were drawn in the periphery (1/4 distance of the line from the outer edge of the flatmount), midperiphery (1/2 distance), and center (3/4 distance). Example of midperipheral ROI.

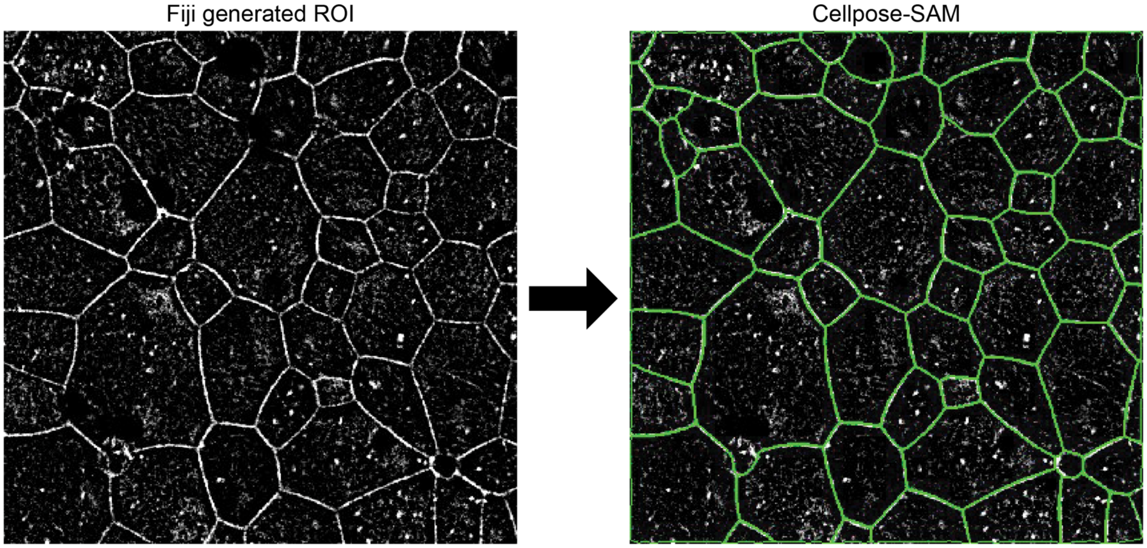


**Fig. S34: CellPose-SAM method for segmentation of RPE cells.** CellPose-SAM was used to segment the ROI images from the periphery, midperiphery, and center of the RPE flatmount. The RPE outlines were saved as a text file and imported into Fiji to quantify the RPE counts, area, circularity, hexagonality, neighbor counts, and eccentricity.

### Tables

**Table S1.** Oligonucleotide list

| Oligo ID | Oligonucleotide Sequence (5' to 3') | Oligo Name |
| --- | --- | --- |
| oKES181 | CGGTTATTCAACTTGCACCA | oKES181: RPE65-creERT2 Genotyping Mutant Reverse |
| oKES182 | TGGAGACTAATATCCCTGTGACC | oKES182: RPE65-creERT2 Genotyping Common |
| oKES183 | TGTGTTCTGCAATGTGTGTGT | oKES183: RPE65-creERT2 Genotyping Wildtype Reverse |
| oKES194 | CGTCCTTCTGCTACGTCCCTTC | oKES194: DAAO Genotyping WPRE-F1 FW KI |
| oKES195 | TGCAATACCTTTCTGGGAGTTC | oKES195: DAAO Genotyping Rosa-F1 FW WT |
| oKES196 | CAGATGACTACCTATCCTCCC | oKES196: DAAO Genotyping Rosa-R1 RV |
| oKES277 | GCGGTCTGGCAGTAAAAACTATC | oKES277: Tie2cre Genotyping (oIMR1084 Cre FW) |
| oKES278 | GTGAAACAGCATTGCTGTCACTT | oKES278: Tie2cre Genotyping (oIMR1085 Cre RV) |
| oKES279 | CTAGGCCACAGAATTGAAAGATCT | oKES279: Tie2cre Genotyping (oIMR7338 Internal Positive Control FW) |
| oKES280 | GTAGGTGGAAATTCTAGCATCATCC | oKES280: Tie2cre Genotyping (oIMR7339 Internal Positive Control RV) |

**Table S2.** Antibody list

| Antibody Target | Host | Company | Product ID | Dilution |
| --- | --- | --- | --- | --- |
| Phalloidin-647 | | Thermo Scientific | A22287 | 1:100 |
| Streptavidin-TexasRed | | Vector Laboratories | SA-5006-1 | 1:200 |
| Iba1 | Rabbit | GeneTex | GTX100042 | 1:200 |
| GFP | Chick | Aves Labs | GFP-1020 | 1:3000 |
| 8-OHdG | Rabbit | Thermo Scientific | bs-1278R | 1:200 |
| 4-HNE | Rabbit | Thermo Scientific | bs-6313R | 1:200 |
| CD68 | Rat | Abcam | ab53444 | 1:250 |
| iNOS | Mouse | R&D | MAB9502 | 1:100 |
